# Detecting local correlation patterns in single-cell data with LoCo

**DOI:** 10.64898/2026.12.21.775762

**Authors:** Tim Stohn, Matt Hancock, Evert Bosdriesz, Lodewyk F.A. Wessels

## Abstract

Cellular phenotypes and behaviours are driven by complex, interacting networks of genes and proteins. While correlations between (groups of) genes are widely used to infer functional relationships in single-cell data, existing approaches typically calculate correlations across entire datasets or rely on predefined discrete clusters. Because cellular populations frequently exhibit continuous transitions rather than well-separated clusters, hard clustering can obscure locally structured correlation patterns that change gradually across cell states. To address this limitation, we introduce Local Correlation (LoCo), a novel method designed to detect context-specific correlation patterns directly within the continuous single-cell space.

Rather than partitioning cells into discrete groups, LoCo defines local neighbourhoods of phenotypically similar cells, computes pairwise correlations within each neighbourhood, and evaluates the smoothness of the changes in correlations across the single-cell space using a Laplacian-based scoring framework. We demonstrate that LoCo can detect local correlations using simulated single-cell trajectories, a public single-cell protein dataset of EGF dose-response dynamics, and a scRNA-seq dataset of haematopoietic differentiation. These results show that LoCo recovers context-dependent signalling relationships and gene–gene correlations that are difficult to resolve with global correlation analyses.

## Introduction

Rather than functioning in isolation, genes and proteins work in concert to shape cellular behaviour and phenotypes. Molecular systems such as gene regulatory networks and signalling pathways drive key biological processes from cell differentiation to stress responses. By using co-activation, inhibition, and feedback loops, these complex networks encode the regulatory logic necessary to execute biological functions.

To uncover functional connections between features, such as genes or proteins, in single-cell datasets, researchers increasingly rely on methods that measure statistical dependence between features, such as correlation and mutual information. As the quality of single-cell data continue to improve, the field looks not only at isolated biological features, but also at how they co-vary, allowing us to infer the underlying dynamics of the biological system [1]. Methods for doing so range from simple pairwise feature associations to complex network modelling. These methods have been applied to both single-cell RNA-seq [2, 3] and single-cell protein measurements [4, 5]. Correlations are typically computed either across the whole dataset or within predefined cell populations. For example, following single-cell clustering, these approaches are applied to identify co-expressed genes or proteins within specific cell types or conditions. Such analyses have been used to characterize feature relationships, signalling interactions, condition-specific responses and correlation networks [2, 3, 6–11]. Furthermore, alternative co-variation metrics such as DREMI, which are based on mutual information, have been developed to characterize relationships between feature pairs [12] and have been applied to CyTOF data to study protein–protein interactions [13–15]. Beyond pairwise associations, several methods aim to infer structured gene–gene interaction networks from single-cell data. For instance, WGCNA constructs weighted co-expression networks to identify modules of globally co-regulated genes, typically applied to aggregated or pseudo-bulked single-cell data [16, 17]. Similarly, regulatory network inference approaches such as SCENIC [18, 19] and GENIE3 [20] leverage co-expression and tree-based methods to reconstruct gene regulatory networks. These approaches demonstrate the value of correlation-based methods to uncover functional relationships in biology. However, most current methods operate on whole single-cell datasets or pre-calculated single-cell clusters.

The measurements produced by single-cell profiling technologies represent each cell as a point in the single-cell space, a high-dimensional space spanned by all measured features. Within this space, cellular populations representing processes such as differentiation, cell-cycle progression, or signalling typically lie on continuous, potentially lower-dimensional spaces. Traditional approaches for analysing relationships between features like genes or proteins implicitly assume that these relationships are constant across a whole dataset or within a predefined cluster. They therefore overlook the continuous nature of biological systems and fail to capture how regulatory interactions change gradually across the single-cell space. In reality, single-cell populations exhibit continuous transitions across the single-cell space, representing, for instance, signalling dependencies that are transiently activated. Therefore, correlations can change in a smooth, context-dependent manner as cells progress through developmental trajectories that are spread out across the single-cell space. Discrete clustering imposes artificial boundaries on what is often a continuous cellular landscape, potentially obscuring correlation patterns that do not align with predefined groups.

Some existing differential abundance frameworks already operate directly on the continuous single-cell space to identify local regions associated with specific experimental conditions. For instance, Milo quantifies changes within neighbourhoods of cells [21] and MELD estimates continuous densities of sample conditions across the single-cell space [22]. To circumvent the limitations of clustering, unsupervised feature selection can be done on the continuous data itself, employing the graph Laplacian to isolate features that preserve the local structure of the data [23]. For instance, the Multiscale Laplacian Score (MLS) uses network geometry to identify features whose expression patterns form smooth, continuous gradients across the single-cell space. MLS aims to capture true biological trends while filtering out random noise at multiple levels of detail [24]. Laplacian scores have also been used for cluster-independent differential expression analysis and detecting spatial expression patterns of genes [25]. However, these methods describe the abundance or expression of individual features, not how correlations between features change across the single-cell space. Some methods have looked beyond global correlations. Hotspot identifies modules of genes whose expression is locally autocorrelated on a cell–cell similarity graph [26], and scHOT tests whether correlations between genes change along a predefined ordering of cells, such as pseudotime, or across physical space [27]. However, to the best of our knowledge, no approach has been proposed that screens all feature pairs for correlations that vary smoothly across the high-dimensional single-cell space, without relying on discrete clusters or a predefined ordering of cells. To fill this gap, we introduce *LoCo* (Local Correlation), a method designed to detect local correlation patterns within the continuous single-cell space. In this context, *local* specifically refers to a subregion within the continuous high-dimensional single-cell space. LoCo bypasses the need for discrete clustering or predefined ordering by defining local neighbourhoods of phenotypically similar cells, constructed using either the full feature space or a biologically informed subset thereof. By computing pairwise correlations exclusively within each neighbourhood, LoCo uncovers context-specific co-variation patterns that are otherwise masked in global analyses. Next, LoCo creates a graph of neighbourhoods that are connected based on their proximity within the single-cell space. LoCo then evaluates correlations between feature pairs using the Laplacian score to prioritize correlations that exhibit substantial global variation across all neighbourhoods while varying smoothly between connected neighbourhoods. The premise underlying LoCo is that feature pairs whose correlation patterns exhibit high global variance, yet change gradually between adjacent neighbourhoods, may reflect gradual regulatory changes along the single-cell space.

We illustrate LoCo using a simulated toy dataset to show how it can improve the detection of correlation patterns as compared to cluster-based analyses. We then apply LoCo to a single-cell protein dataset generated with the 4i technology [28] and to a large scRNA-seq dataset of haematopoietic differentiation [29], showing how LoCo recovers context-dependent signalling relationships and lineage-specific gene correlations that are difficult to resolve in a global analysis.

## Methods

### LoCo calculates and scores correlations in local neighbourhoods

LoCo identifies correlations that are structured across the single-cell space by leveraging local neighbourhood information. To achieve this, LoCo is divided into the following four steps (each detailed below): (1) the creation of the local neighbourhoods, (2) calculation of correlations between all feature pairs in all neighbourhoods, (3) calculation of the Laplacian scores and their p-values to prioritize correlations that vary strongly globally but smoothly locally, and optionally (4) detection of feature sets from a consensus graph where nodes are features and edges connect nodes if the correlation between these was identified as a local correlation in the previous step 3. LoCo is a multi-threaded C++ tool optimized to simultaneously process up to tens of thousands of single-cell neighbourhoods and hundreds to thousands of molecular features (See Supplementary Information: Runtime and memory usage of LoCo and Figs. S1 and S2).

#### Step 1: Creation of neighbourhoods

First, a set of anchor cells is sampled randomly, and for each anchor a local neighbourhood is constructed from its *k* nearest neighbours, defined by Manhattan distance. From these neighbourhoods, a graph is constructed where each node represents a neighbourhood and edges connect neighbourhoods whose anchor cells are within close proximity, determined by Manhattan distance to the 5 nearest anchors by default. The number of neighbourhoods generated by LoCo is determined by dividing the total number of cells in the dataset by the specified neighbourhood size (the number of cells within each neighbourhood). This default parametrization limits redundant sharing of individual cells across multiple neighbourhoods, thereby minimizing artificial inflation of significant correlation changes (Supplementary Information: Effect of number of neighbourhoods on LoCo).

#### Step 2: Calculating correlations across neighbourhoods

Within each neighbourhood, pairwise correlations between all feature pairs are computed, resulting in a local correlation value for each feature pair in each neighbourhood of the graph. LoCo computes Spearman correlations by default with Pearson correlation available as a user-specified option. Spearman correlations have the advantage that they are robust towards outliers and can capture non-linear monotonic relationships between features which are often present in biological systems, such as sigmoidal activation dynamics in signalling pathways. LoCo filters feature pairs by a minimum absolute correlation strength and presence in a minimum number of neighbourhoods, to discard spurious correlations and retain only consistently detected pairs. By default, this is a correlation of 0.5 in at least 1% of the neighbourhoods.

#### Step 3: Calculation of the Laplacian score

To quantify how smoothly correlations vary across the single-cell space, LoCo computes a Laplacian score for the correlations of each feature pair on the neighbourhood graph from step 1. The Laplacian score for a feature pair is defined as the weighted sum of squared differences of the correlations across connected neighbourhood pairs, normalized by the degree-weighted variance, as introduced by He et al. [23]. Formally, for a given feature pair, let *V* be the set of neighbourhoods with a defined correlation, *E* the set of undirected edges between them with weights *w_ij_* (*w_ij_* = 0 if *i* and *j* are not connected), and *x_i_* the correlation in neighbourhood *i*. The Laplacian score is then defined as

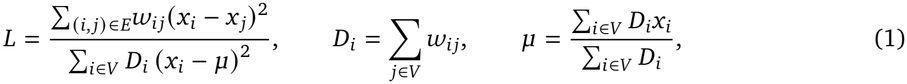

where the denominator is the degree-weighted variance of the correlation values across the neighbourhoods in *V*, with *D_i_* the weighted degree of neighbourhood *i* and *μ* the degree-weighted mean. A low score indicates that the feature pair has a large variance in correlations and that correlations change smoothly across neighbourhoods.

Edge weights *w_ij_* are defined via a Gaussian kernel on the Manhattan distance *d_ij_* between the anchor cells of neighbourhoods *i* and *j*,

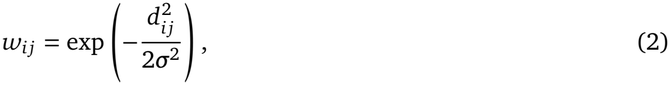

where the bandwidth *σ* is set to the median Manhattan distance across all edges of the graph, so that two neighbourhoods at the median distance receive a weight of *e*^−1/2^. Neighbourhoods with an undefined correlation are left out together with their edges, and *D_i_* and *μ* are computed on the remaining graph. This is especially relevant for scRNA-seq data with many drop-outs and often undefined correlations in neighbourhoods.

Statistical significance is assessed by permutation analysis. The neighbourhood graph topology is kept fixed, while the correlation values for each feature pair are randomly shuffled across the neighbourhoods in *V* (neighbourhoods without a defined correlation stay fixed). This is repeated 500 times by default, generating a null distribution of Laplacian scores for each feature pair under the assumption that correlations are not structured across the neighbourhood graph. Empirical *p*-values are computed as *p* = (*r*+1)/(*n*_perm_ + 1), where *r* is the number of permutations with a Laplacian score lower than or equal to the observed score and *n*_perm_ the number of permutations, and are corrected for multiple testing across all feature pairs with the Benjamini–Hochberg procedure.

As LoCo detects and filters correlations on the single-cell space, its results depend on how this space is constructed. In many applications, prior knowledge distinguishes features that define cell states (e.g., cell-cycle or treatment-response markers) from those that capture specific biological programmes, such as signalling pathways or gene regulatory networks [4, 28]. LoCo therefore allows independent specification of which feature sets are used for neighbourhood construction and which for correlation analysis. Additionally, low-dimensional representations of the original data can be used to construct the neighbourhood graph. This can be particularly useful for datasets with many noisy features such as scRNA-seq data. Constructing the graph in a lower-dimensional space (e.g., using the first 100 principal components) may help capture the underlying structure. Correlations between feature pairs can then be identified by examining whether their values vary smoothly across neighbourhoods in this space.

#### Step 4: Detection of correlated feature sets

Finally, to identify coordinated biological programmes, LoCo optionally groups features into feature sets by constructing a global consensus graph of local correlations (Fig. S3). Nodes represent features, and edges are drawn between features whose correlations exceed the thresholds for strength and minimum number of neighbourhoods set in step 2 and that have a significant Laplacian score in step 3.

These feature sets are extracted by identifying subgraphs within the consensus graph based on minimum set sizes and connectivity rules, including fully connected subgraphs (cliques), maximal connected subgraphs, or dense subgraphs where nodes must have a minimum degree.

### Simulation of correlated signalling programmes

To evaluate our method, we simulated single-cell data containing three correlated signalling programmes that were activated in specific regions of the single-cell space. We simulated 20,000 cells along a pseudotime trajectory, with each cell assigned to a pseudotime point representing its progression. Beyond a defined branching point, cells were assigned a branch identity, resulting in a gradual transition of cells along the trajectory up to the branching point and bifurcation into two distinct branches. The branching point was set at pseudotime *t* = 0.7, beyond which cells were randomly assigned to one of two branches with equal probability. In total, 15 features were simulated across three groups. Five global state space features (G1–G5) encoded the overall trajectory structure: three features varied linearly along pseudotime, capturing the progressive change in cell state, while two features were activated exclusively along one of the two branches, encoding the bifurcation itself. These global features carried no programme-specific correlation structure and served solely to define the geometry of the single-cell space. The remaining ten features were divided equally between the middle programme (M1–M5) and the two branch-specific end programmes (E1–E5).

This pseudotime trajectory is intended to represent a single-cell space with cells occupying different states with different local correlation patterns. Along this pseudotime trajectory we assigned three areas in this single-cell space to different cell states with their own correlation programmes.

For each of the three simulated programmes, every cell was assigned a latent intensity parameter *α* ∈ [0, 1], representing the local strength of the corresponding correlation programme along the pseudotemporal trajectory. Cells sharing the same *α* value were grouped into discrete bins, and feature counts were jointly sampled from a multivariate Gaussian distribution with the covariance

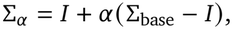

where Σ_base_ encodes the target correlation pattern of the respective programme features and *I* denotes the identity matrix. Finally, Gaussian noise with a standard deviation of 1.0 was added to all features to mimic measurement variability.

This formulation ensures that *α* = 0 corresponds to independent features, while increasing *α* progressively strengthens the imposed correlation structure up to a maximum correlation of *r*_max_ ≈ 0.8. In this way, *α* controls the emergence of structured co-variation within local regions of the single-cell space.

Two types of correlation programmes were simulated:

**1. Middle programme:** This programme consisted of five features representing a transient signalling module active only within a central region of pseudotime. The corresponding *α* profile increased towards the centre of the trajectory and decreased again towards both ends, forming a localized peak of correlation activity. Within this window, higher *α* values induced stronger correlations among the five features, whereas cells outside the active region (*α* = 0) exhibited independent feature distributions. Intermediate *α* values resulted in proportionally scaled correlations, reaching a maximum of *r*_max_ ≈ 0.8 at the peak.
**2. Two branch programmes:** Two branch-specific programmes (each consisting of three features where one feature was shared across both programmes) were activated exclusively along their respective branches. In contrast to the middle programme, the branch programmes exhibited monotonic activation: *α* values increased gradually along each branch towards terminal states. As in the middle programme, only the predefined feature sets were coupled, while all other features remained independent. Increasing *α* values progressively strengthened the correlations between branch-specific features, reaching *r*_max_ ≈ 0.8 at the end of each branch.

Running LoCo with default parameters (100 cells per neighbourhood and a minimum correlation of 0.5 in 1% of neighbourhoods) identified only a single locally correlated feature pair (E1–E2). As the simulated correlations were confined to highly localized regions, we relaxed the correlation threshold to 0.4, which increased the number of detected correlated feature pairs to 16.

To compare LoCo with a cluster-based analysis, we z-scored all simulated features, built a shared nearest-neighbour graph with 20 neighbours and clustered the cells with Leiden clustering at resolutions of 0.1, 0.3, 0.4 and 0.5. Each clustering was repeated ten times with different seeds. Within every cluster of at least 75 cells we calculated Spearman correlations and kept the maximum correlation of each true-positive feature pair across all clusters. For LoCo we used neighbourhoods of 75 cells and a correlation threshold of 0.4, ran it ten times with different seeds and kept the maximum correlation of each true-positive feature pair across all neighbourhoods. For both approaches the maximum correlations were averaged over the ten runs.

#### Processing 4i data

Single-cell signalling responses to epidermal growth factor (EGF) across five concentrations were obtained from the publicly available dataset of Kramer and colleagues, comprising multiplexed immunofluorescence measurements of 28 markers across approximately 118,000 human epithelial cells [28]. Raw antibody intensity measurements were quality-controlled by removing cells with globally low total signal across markers, defined as the bottom 1% of total summed intensities per cell. Protein counts were normalized using a log_2_ (*x* + 1) transformation to account for zero inflation and heteroscedasticity in intensity distributions.

Finally, marker intensities were z-score standardized to ensure comparability across features prior to downstream correlation and network-based analyses. Cells exhibiting low ERGIC53 and Dynamin expression were excluded from the figures of the UMAPs of the 4i analysis (Fig. 3a,b,d). These populations emerged under high-dose EGF stimulation and represented discrete cellular states rather than cells that respond gradually to the EGF stimulation. By removing these cells we focused on the continuous, dose-dependent dynamics (Fig. S6, Fig. S7).

#### Processing scRNA-seq data

We applied LoCo to a mouse haematopoiesis dataset, which combines single-cell RNA sequencing with lineage tracing to characterize cells during haematopoietic differentiation [29]. Processed single-cell RNA sequencing data of the in vivo mouse bone marrow samples were obtained from the Gene Expression Omnibus (GEO; accession GSM4185643). The count matrix was imported into Seurat (v5), and the cell type annotations of the original publication were used throughout this study. Log-normalized RNA expression values were extracted from the RNA assay and used as input for local correlation analysis. To reduce noise while retaining lineage-informative genes, genes were first filtered based on their prevalence within annotated cell types. Specifically, genes were retained if they were detected in at least 20% of cells within at least one annotated cell type. Genes corresponding to mitochondrial transcripts (MT-/mt-), ribosomal proteins (RPL/RPS), T-cell receptor genes (TRA, TRB, TRD and TRG loci), and predicted *Rik* genes were excluded from further analysis, as these features primarily reflect technical variation, clonotype identity, or poorly annotated transcripts rather than biologically informative transcriptional programmes. We kept the 500 most variable genes after filtering as input for LoCo.

### Detecting local correlations in scRNA-seq data with LoCo

We ran LoCo to detect local correlations among the 500 most variable genes and additionally used the top 50 principal components of these 500 genes as cell-state features to construct the neighbourhoods. Many genes have zero counts in most cells and many correlations are defined in only a few neighbourhoods (Fig. S10b). Therefore, during the calculation of the Laplacian score we excluded neighbourhoods per gene-pair where less than 20% of cells had both genes measured (`minFractionNonZeroCells` = 0.2) and ran LoCo with 200 cells per neighbourhood (Fig. S10a). We first ran LoCo once without a threshold on the minimal absolute local correlation per feature pair to obtain neighbourhoods, local correlations, and Laplacian scores used in all downstream analyses. To filter for robust local correlations we additionally ran LoCo ten times with a minimum absolute local correlation threshold of 0.25 (`correlationCutoff` = 0.25). Feature pairs with a Benjamini–Hochberg-adjusted *p*-value ≤ 0.05 in at least 80% of those runs were retained as robust correlations (Fig. S10c).

To analyse the differentiation axis of neutrophils, B-cells and erythrocytes we created a pseudotime ordering of cells with Slingshot [30]. Neighbourhoods were ordered along this pseudotime by the average pseudotime of all the cells within this neighbourhood.

For the more detailed analysis of the neutrophil differentiation axis we selected all correlated feature pairs that had measured correlations in at least 10% of neighbourhoods along the trajectory. The pseudotime-ordered neighbourhoods were then divided into contiguous segments. To this end, we placed the segment boundaries to minimize the within-segment variance of the local correlations, summed over all segments and feature pairs. We increased the number of segments until adding an additional segment reduced within-segment variance by less than 5% of the total variance along the unsegmented trajectory. This resulted in five segments: S1 (pseudotime 0.00–0.27), S2 (0.27–0.41), S3 (0.41–0.56), S4 (0.56–0.71) and S5 (0.71–1.00).

We created the gene correlation network of the neutrophil trajectory from local correlations between gene pairs that were detected by LoCo. Step 4 of LoCo constructs a graph from local correlations and extracts connected components to group features into broader sets. We ran LoCo on the scRNA-seq dataset with 500 genes and filtered gene pairs with an absolute local correlation cutoff of 0.25, which yields many locally correlated pairs across a wide range of correlation strengths. To avoid merging distinct sets across edges of weak local correlations, we did not use feature sets of step 4 and instead constructed a graph with edges weighted by absolute local correlations between genes and partitioned genes using Leiden clustering. Each edge was weighted by the 90th percentile of the absolute local correlations between the gene pair across all neighbourhoods of the neutrophil trajectory. Genes were then grouped into modules using Leiden clustering (resolution 0.8) on this weighted graph [31].

Functional enrichment analysis was performed on genes assigned to Leiden clusters L1–L4 for the five pseudotime segments (S1–S5). For each Leiden cluster and segment, unique gene sets were subjected to over-representation analysis using Gene Ontology Biological Process (GO:BP) [32, 33], Reactome [34], and MSigDB Hallmark gene sets [35]. Mouse gene symbols were mapped to Entrez identifiers using org.Mm.eg.db, and enrichment analyses were performed using the R packages clusterProfiler and ReactomePA [36, 37]. The default gene universes of the respective annotation databases were used as backgrounds for enrichment testing.

To visualize functional enrichment patterns, the five most significantly enriched pathways were selected independently for each Leiden cluster and segment. Pathways were ranked according to their minimum Benjamini–Hochberg-adjusted p-value (FDR) across all five segments, retaining unique pathway–database combinations. The selected pathways were subsequently visualized across S1–S5 to assess variation in enrichment between segments.

## Results

### LoCo detects local correlations that change gradually across the single-cell space

Similar to the neighbourhood-based method Milo, which models differential abundance of cell types or conditions [21] restricted to local regions, LoCo detects correlations that are restricted to local regions in the single-cell space. LoCo takes the single-cell feature matrix as input and returns a filtered list of correlations that vary strongly but smoothly across the single-cell space (Fig. 1a). By actively filtering for feature pairs with high global variability and smooth changes in their correlation across the single-cell space, LoCo aims to recover biologically informative correlations, such as cell-state-dependent signalling dynamics.

**Figure 1:**
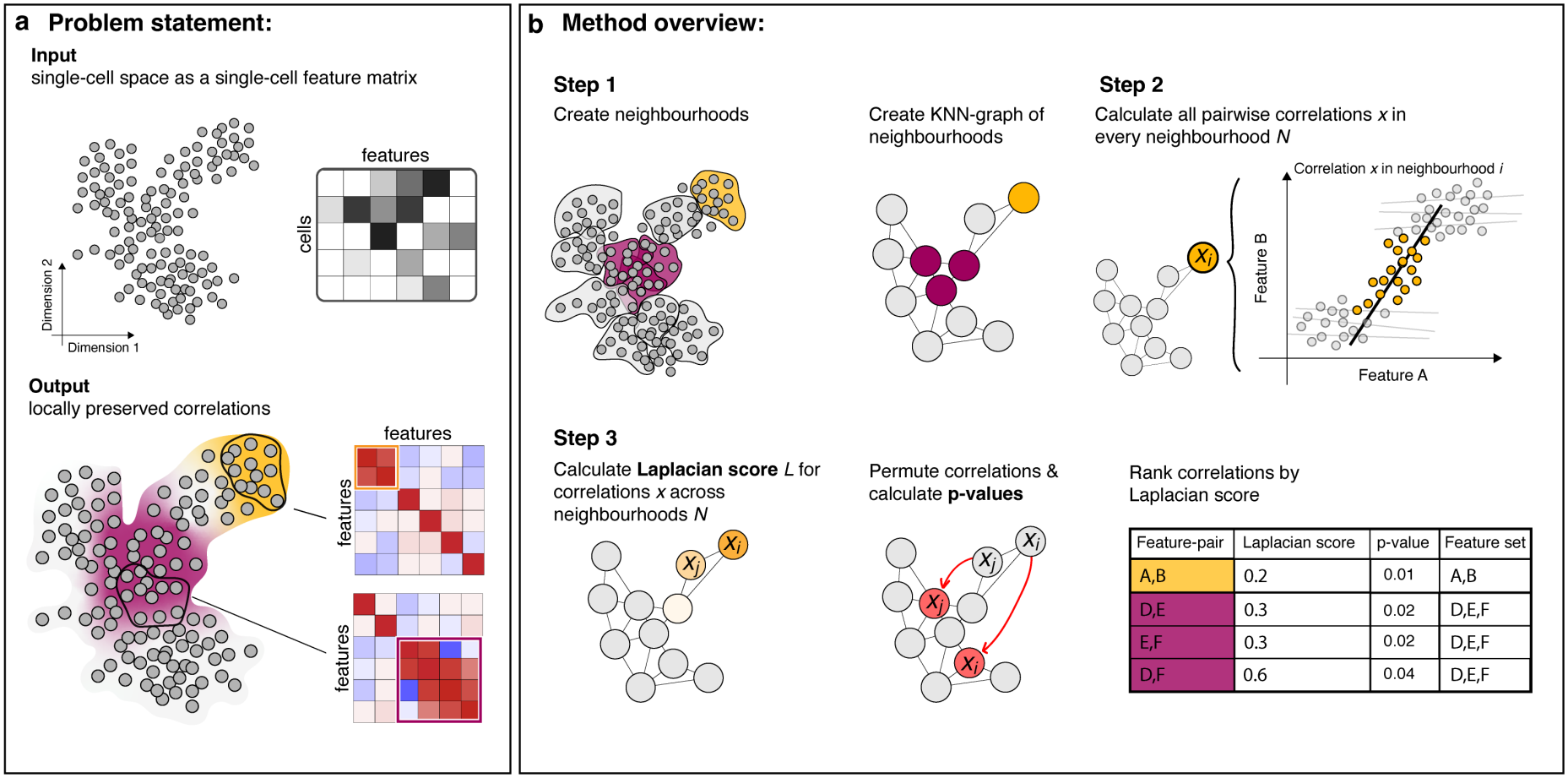
Overview of LoCo: **(a)** As input LoCo takes a single-cell feature matrix. LoCo outputs pairs of features which correlate in restricted regions of the single-cell space and change smoothly through this space. **(b)** Steps in the LoCo analysis: (1) LoCo first creates cell neighbourhoods by sampling anchor-cells around which LoCo creates neighbourhoods. From these neighbourhoods LoCo creates a kNN-graph in which every node represents one neighbourhood. (2) LoCo calculates correlations *x* for all feature pairs in every neighbourhood *N*. (3) LoCo calculates a Laplacian score for every correlation (favouring low Laplacian scores). Small differences in correlation between connected neighbourhoods and a large variance in correlation across all neighbourhoods result in small Laplacian scores. To derive empirical p-values for the distribution of correlations across the single-cell space LoCo shuffles the correlations that are assigned to each neighbourhood and re-calculates the Laplacian score. LoCo reports correlations between feature pairs filtered by the Laplacian score with p-values, and optionally reports the feature sets in which this correlation appears.

To achieve this, LoCo generates neighbourhoods (groups of locally similar cells), calculates Spearman correlations between all feature pairs within each neighbourhood (Fig. 1b) and ranks these by the Laplacian score to retain correlations that show large global variation but locally smooth variation. LoCo operates on the premise that biologically meaningful correlation patterns exhibit high global variability but low local variance, reflecting smooth, continuous transitions across cellular states. In this framework, the Laplacian score effectively filters out uninformative features. Correlations that do not vary across the single-cell space - signals that could easily be captured by standard global metrics - give rise to high Laplacian scores and are filtered out. Conversely, highly volatile patterns driven by stochastic fluctuations between adjacent neighbourhoods also lead to high Laplacian scores. Selecting low Laplacian scores therefore keeps correlations that vary strongly across the single-cell space but change gradually between neighbouring regions. Optionally, LoCo can return sets of correlated features (Methods, LoCo: Step 4). To this end, LoCo aggregates neighbourhood-specific correlations into a global consensus graph, in which nodes represent features and edges connect features whose correlations exceed the strength and minimum-neighbourhood thresholds specified in Step 2 and that have a significant Laplacian score (Step 3). Features are then grouped into sets that collectively constitute biological programmes. Such programmes may span multiple neighbourhoods — with different features active at distinct stages — and are intended as a starting point for users to further explore the underlying correlation structure (Fig. S3).

### LoCo detects local correlations in simulated data

To demonstrate the workflow of LoCo, we simulated a toy dataset of 20,000 cells arranged along a pseudotime trajectory with a branching point at *t* = 0.7 (Fig. 2a). Fifteen features were divided into three groups: five global state-space features encoding the overall trajectory structure (G1–G5), five middle-programme features (M1–M5) with peak correlation activity in a central pseudotime window, and five branch-specific features activated along the two terminal branches for end-programme 1 (E1–E3) and end-programme 2 (E3–E5). Correlation strengths within each programme varied continuously along the trajectory, such that features were only strongly correlated within their respective active regions up to a correlation of 0.8. As a consequence, the three correlation programmes are highly preserved within their specific regions in the single-cell space but are largely obscured at the global level, where only the middle programme remains detectable (Fig. 2b).

**Figure 2:**
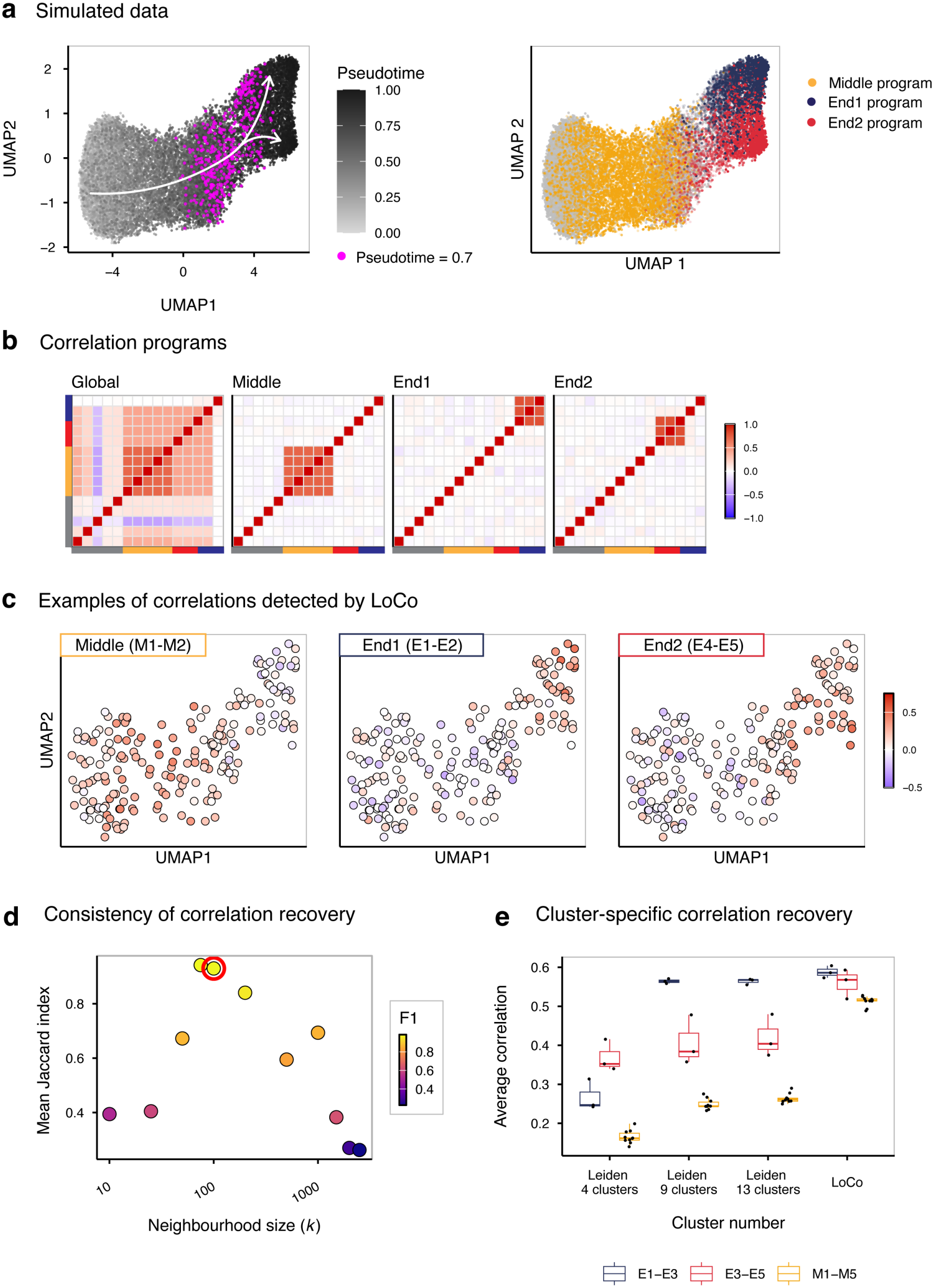
LoCo captures local correlation structures in simulated data: **(a)** UMAP embedding of simulated single-cell data. In the left UMAP cells are coloured by pseudotime in grey with cells at pseudotime 0.7 in magenta. From this point on cells were simulated with either the end-programme 1 or 2 active (indicated with the white arrow). In the right UMAP each cell is coloured according to the activity of three simulated programmes (set of correlations between selected features): the middle transient programme (*yellow*), end-programme 1 (*blue*), and end-programme 2 (*red*). Cells with no active programme are shown in grey. **(b)** Global correlation matrix (all cells) and correlation matrices for the three regions in which the three simulated programmes are active. Features are coloured according to the programme in which they are active: state-space features (grey), the middle transient programme (*yellow*), end-programme 1 (*blue*), and end-programme 2 (*red*). **(c)** Neighbourhoods sampled by LoCo are plotted in the same UMAP embedding as used in panel a. Neighbourhoods are coloured by the correlations between the first two features for the middle programme and the two unique features for the end programmes. **(d)** Robustness of local correlation detection across varying neighbourhood sizes *k*. Points show the mean Jaccard index across all pairwise comparisons of 10 independent LoCo runs, where the Jaccard index measures the fraction of shared significant feature pairs between each pair of runs. Point colour indicates the F1 score, reflecting the recovery accuracy of ground-truth correlations from the three simulated programmes. **(e)** Comparison of maximum correlation recovery between LoCo and discrete clustering. Values represent the highest detected pairwise correlation among features of the three simulated programmes, either using LoCo (reporting the maximum correlation across all continuous neighbourhoods) or Leiden clustering across varying resolution parameters (reporting the maximum correlation across all discrete clusters). Clustering results represent the mean of 10 independent runs per cluster count.

We applied LoCo to this simulated dataset and evaluated its ability to recover the three ground-truth correlation programmes. The true-positive feature pairs exhibited p-values well below 0.05 and, with the exception of two cases, consistently showed lower Laplacian scores than false-positive pairs (Fig. S4a). To place these correlations in the context of the single-cell space, LoCo enables visualization of correlated features by projecting local neighbourhoods and the associated correlations of features onto the UMAP embedding of the raw data. We illustrate this for representative feature pairs from the three correlation programmes (M1–M2, E1–E2, and E4–E5), highlighting their localized structure (Fig. 2c).

LoCo detects local correlations by calculating correlation coefficients across cells within localized neighbourhoods. Consequently, the neighbourhood size (the number of cells per neighbourhood) strongly affects the detection of correlation patterns (Fig. S4b-d). The neighbourhood size dictates the granularity at which local correlations are resolved and the number of neighbourhoods governs how comprehensively the single-cell space is sampled. Optimizing the neighbourhood size is important since excessively large neighbourhoods can mask distinct local correlation patterns by averaging over too many cells, whereas overly small neighbourhoods introduce stochastic noise. Additionally, the number of neighbourhoods is an important parameter to calibrate. While too few neighbourhoods result in sparse sampling that can miss true-positive correlations, an excessively large number leads to oversampling. Such oversampling creates substantial overlap where individual cells are shared across neighbourhoods, which artificially smooths correlations, lowers p-values and introduces false positive significant Laplacian scores (Supplementary Information: Effect of number of neighbourhoods on LoCo, Fig. S4e,f).

To address these trade-offs, LoCo by default sets the number of neighbourhoods automatically to *N_c_*/*k*, where *N_c_* is the total number of cells and *k* is the number of cells per neighbourhood. However, the neighbourhood size (*k*) itself must still be selected for each specific analysis. To demonstrate the impact of neighbourhood size under this automatic selection scheme, we evaluated correlation recovery in the simulated data across an array of values for *k*. Result stability was assessed with the mean Jaccard index. To calculate the mean Jaccard index, we extracted all feature pairs with a significant Laplacian score across ten repeats and averaged the fraction of significant pairs shared between every pair of runs (Fig. 2d). At small neighbourhood sizes (fewer than 100 cells), many false-positive pairs are detected (Fig. S4b), arising from the stochastic occurrence of strong correlations in small cell subsets. Conversely, at overly large neighbourhood sizes, LoCo loses the sensitivity required to detect true but localized correlations or completely misses key regions due to the reduced number of sampled neighbourhoods overall. For neighbourhoods of approximately 100 cells the results are stable across simulations and the best performance as evaluated by the F1 score is achieved (Fig. 2d). By varying the neighbourhood size the user can define a neighbourhood size which leads to a stable recovery of the same feature pairs with significant Laplacian scores across repeats. Generally, we recommend specifying only the neighbourhood size rather than the number of neighbourhoods to avoid artificially inflating significant Laplacian scores.

### Recovering correlated regions with LoCo compared to standard clustering

Many biological processes are best represented as continuous trajectories or smoothly varying state spaces, where clear cluster boundaries are absent. However, many standard bioinformatics pipelines cluster their single-cell data into discrete clusters and study correlations between features within these clusters. In contrast, LoCo detects regions defined by specific correlation patterns without requiring a clustering step. To evaluate the extent to which LoCo improves the detection of localized correlation patterns, we compared it with cluster-based approaches. To this end we clustered the data using Leiden clustering at various resolution parameters [31]. We repeated each analysis ten times and retained the maximum correlation strengths for all true-positive pairs (feature pairs simulated to be correlated) and took the average across the repeats. Similarly, we ran LoCo ten times with different seeds for random neighbourhood creation and retained the maximum correlation for all true-positive pairs (Fig. 2e). The clustering-based approach generally assigns correlation strengths below a value of 0.5 to true-positive correlations (correlations between features of the middle and the two end programmes), whereas LoCo finds neighbourhoods with correlations between 0.5 and 0.6. For 9 and 13 clusters only correlations of the end-programme 1 were found at similar strength as correlations found by LoCo. To extend the comparison, we clustered neighbourhoods of LoCo by their significant local correlations. Neighbourhoods with the same active programme are grouped together (Fig. S5a). However, clustering individual cells on their feature values does not group cells of the three correlation programmes together. Additionally, when running LoCo with the optional step 4 (Methods, LoCo: Step 4), LoCo correctly grouped features into sets that covary across the single-cell space, which highlights the shared feature E3 in the two end programmes (Fig. S5b). In conclusion, in single-cell data, clustering-based approaches can obscure local correlation structure. LoCo circumvents this limitation by avoiding discrete partitioning and instead estimating correlations across local neighbourhoods.

### LoCo uncovers cell-state dependent correlation structures in signalling pathways

To further demonstrate the value of LoCo we applied the method to a publicly available dataset of single-cell (phospho)protein quantifications generated with the 4i technology [28]. We analysed approximately 118,000 human epithelial cells that were stimulated with increasing doses (0, 6, 10, 25 and 100 ng/ml) of epidermal growth factor (EGF). The dataset contains signalling markers and several markers to describe the cellular state. EGF signalling is a well-characterized pathway that activates a cascade of kinases downstream of EGFR — including ERK and AKT — coordinating cell proliferation, survival, and differentiation [38]. We therefore expect LoCo to recover dose-dependent correlation programmes reflecting the coordinated activation of these signalling nodes. High EGF doses (25 and 100 ng/ml) separated cells well, but at lower doses the response to stimulation is heterogeneous, with cells from various doses clustering together (Fig. 3a).

**Figure 3:**
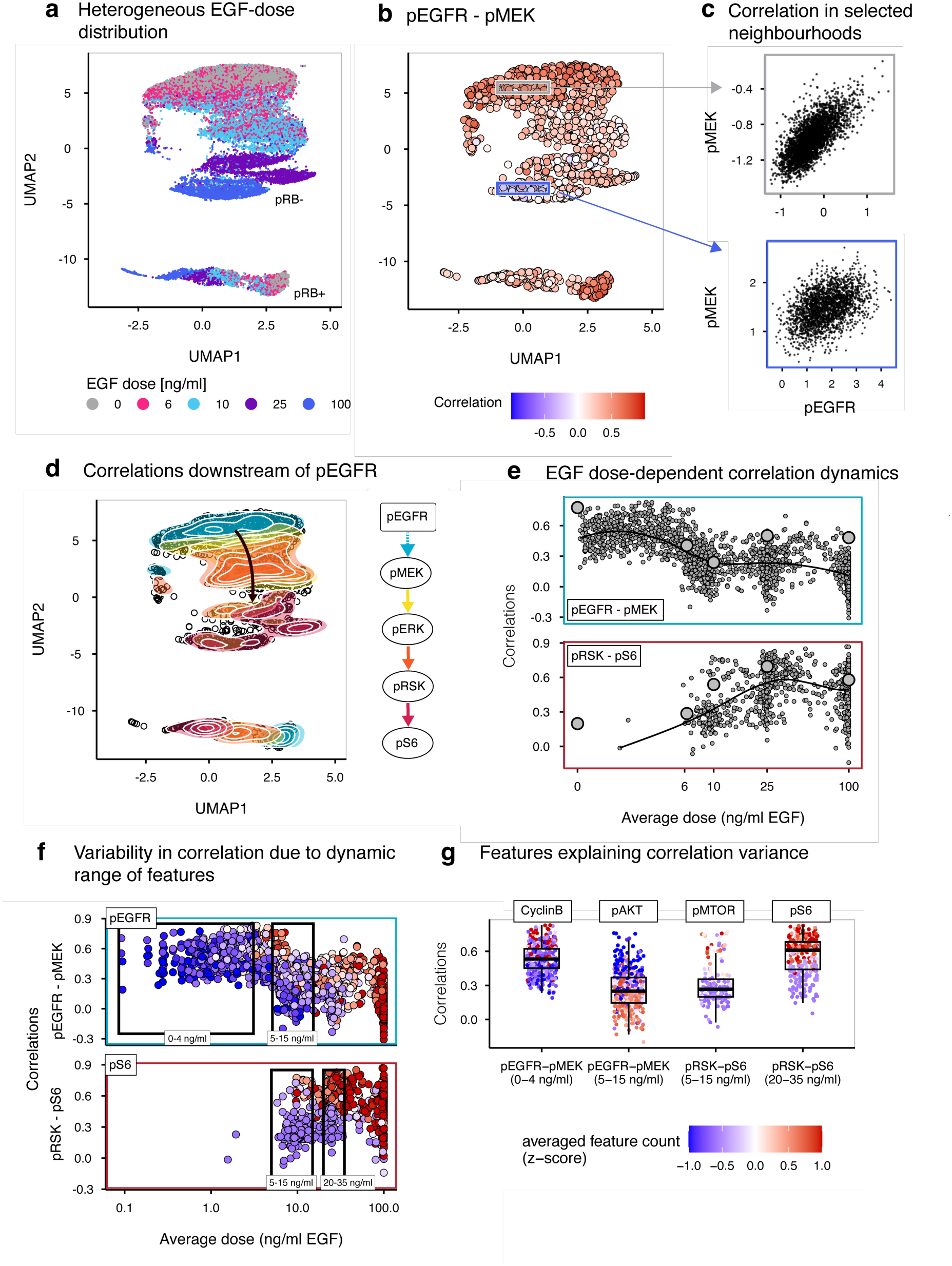
LoCo captures local correlation in 4i data: **(a)** UMAP embedding of cells stimulated with an increasing dose of EGF, coloured by EGF dose. **(b)** Correlations between pEGFR and pMEK in the neighbourhoods sampled by LoCo plotted in the same UMAP space as in panel a. **(c)** Scatterplot of the abundance of pEGFR and pMEK for cells that are in the neighbourhoods that fall within the grey and blue box in b. **(d)** Densities of correlations above 0.5 across all neighbourhoods for interacting protein pairs downstream of pEGFR. **(e)** Correlations between pEGFR–pMEK (top panel) and pRSK–pS6 (bottom panel) plotted against the neighbourhood-averaged EGF dose (small points). For comparison, correlations computed by aggregating all individual cells within their respective experimental EGF-dose groups are superimposed (large points), highlighting how local neighbourhoods reveal underlying signalling heterogeneity obscured by bulk grouping. Solid black lines depict smoothed trend lines. **(f)** Plots as in e coloured by the average pEGFR and pS6 levels in all neighbourhoods. The black boxes indicate two manually selected dose ranges: a low-dose range in which pEGFR and pS6 levels remain stable, and a higher-dose range in which both begin to vary across cells. **(g)** Average marker expression levels across the four EGF-dose regions defined in f. Shown are the features with the largest difference in mean z-scored abundance between neighbourhoods with above- and below-median local correlation.

To select a suitable neighbourhood size, we varied the neighbourhood size from 10 to 10,000 and ran LoCo 10 times for each neighbourhood size. At small neighbourhood sizes almost all feature pairs gave significant results. Using a neighbourhood size of 70 cells gave highly reproducible results with a low number of significant feature pairs (Fig. S6a). LoCo identified 72 feature pairs that showed neighbourhood correlations of at least 0.5 and a Benjamini–Hochberg-adjusted p-value ≤ 0.05. These included many feature pairs downstream of pEGFR that were correlated *locally*, such as pEGFR and pMEK (Fig. 3b). Further downstream pathway pairs (pMEK–pERK, pERK–pRSK, and pRSK–pS6) also exhibit significant Laplacian scores (Fig. S6b). The UMAP embedding reveals two cell populations: a main cluster of pRB-negative cells and a smaller cluster of highly proliferative pRB-positive cells (Fig. 3a, Fig. S7), both of which display similar dose-dependent activation patterns (Fig. 3b). Interestingly, the regions in which these correlations are strong depend on the (average) strength of EGF stimulation in the region (Fig. S8a,b,c). For instance, pEGFR–pMEK is strongly correlated in regions with many cells with low EGF stimulation, and the correlation fades away as both protein levels rise in regions with higher EGF stimulation (Fig. 3c).

In addition to local correlations downstream of pEGFR, LoCo also recovers many correlations in the AKT/ mTOR pathway (Fig. S8d) and between features of signalling pathways and cell-state features (Fig. S8e). Among those are pERK–Dynamin and pERK–Sec13, the latter of which was already highlighted in the original publication as a state marker that contains information about the signalling state of a cell [28]. However, with a more fine-grained focus on the data, LoCo reveals that this correlation is restricted to regions with high EGF stimulation (Fig. S8e). Dynamin and Sec13 are trafficking regulators and the correlation with pERK upon EGF stimulation indicates that EGFR signalling is linked to both endocytic and secretory pathway activity. This aligns with evidence that EGFR trafficking through endosomal compartments shapes the magnitude and duration of ERK activation [39].

### Local correlations reveal dose-dependent signalling in the EGFR pathway

We previously observed that correlation strengths between proteins downstream of pEGFR depend on the EGF dose (Fig. S8a,b,c). To further investigate these dose-dependent effects we calculated the average EGF dose of all cells in every neighbourhood (Fig. S6c). When we compare the correlation strengths between proteins in the EGFR pathway we see that correlations between proteins further upstream in the pathway tend to correlate more strongly in regions with low EGF stimulation whereas proteins further down in the pathway are more strongly correlated at higher EGF doses (Fig. 3d).

To see if our neighbourhood-based approach increases the granularity at which we observe correlations compared to an approach where one would group cells based simply on the dose of stimulation, we plotted the correlations in the EGFR pathway against the EGF dose. Grouping cells per dose or within local neighbourhoods both show how upstream correlations (like pEGFR–pMEK) increase at lower EGF doses and further downstream correlations increase at higher EGF doses (like pRSK–pS6; Fig. 3d, Fig. S9a). However, when grouping cells by dose, correlations stay relatively high after their initial peak of EGF stimulation (especially pEGFR–pMEK and pMEK–pERK (Fig. S9a)). In contrast, neighbourhood-restricted correlations show strong variability, with different neighbourhoods at the same dose level having either high or low correlations (e.g., correlations from 0.2 to 0.8 for pEGFR–pMEK at low EGF doses Fig. 3e), while the *average* correlation across neighbourhoods shows a clear downward trend after an initial peak. This variability in correlations as a response to EGF stimulation can be easily overlooked when grouping cells simply by dose. Studying correlations in neighbourhoods gives a more fine-grained look into correlation patterns.

Average correlations across neighbourhoods between pEGFR and pMEK are high at low EGF doses with a correlation around 0.5 although both proteins have low abundances (Fig. 3e, Fig. S9b). However, at higher doses of around 10 ng/ml, this correlation decreases to below 0.3 on average as pMEK levels approach saturation (Fig. S9c). In contrast, the coupling between pRSK and pS6 remains high at maximal doses, at an average correlation of 0.6 (Fig. 3e). Because neither pRSK nor pS6 saturates, their correlation continues to strengthen as their absolute abundances rise (Fig. S9c). Furthermore, we detected substantial variability of correlations at specific dose points, associated with local variability in protein abundance at specific dose thresholds. For instance, at intermediate doses (5–15 ng/ml EGF), neighbourhoods with elevated pEGFR exhibit stronger pEGFR–pMEK correlations (Fig. 3f). Similarly, at high doses (20–35 ng/ml EGF), variations in pS6 abundance are associated with the strength of the pRSK–pS6 correlation.

To systematically look at the features driving this heterogeneity, we defined two dose bins for the pEGFR–pMEK pair between 0–4 ng/ml and 5–15 ng/ml and for the pRSK–pS6 pair between 5–15 ng/ml and 20–35 ng/ml (Fig. 3f). For both pairs, bins were chosen so that the low-dose bin shows little variation in protein abundance, while the higher-dose bin has high variability in at least one of the two proteins (Fig. 3f). We stratified neighbourhoods within each dose bin into high- and low-correlation groups based on whether their local correlation exceeded the median, and tested for differential abundance of each marker between groups using a Wilcoxon rank-sum test with Benjamini–Hochberg correction for multiple testing. The most significant feature for every dose-bin was highly significant (FDR < 10^−6^).

This analysis showed that at low doses (0–4 ng/ml EGF) the pEGFR–pMEK correlation is higher in neighbourhoods with higher Cyclin B levels (Fig. 3g). In addition to Cyclin B, pRB was also significantly associated with an increase in pEGFR–pMEK correlation (FDR< 10^−5^). The association of high pEGFR–pMEK correlations with high levels of Cyclin B and pRB suggests that cell-cycle progression influences MAPK signalling activity. Conversely, at intermediate doses (5–15 ng/ml EGF), the low-correlation group is characterized by significantly higher pAKT levels (Fig. 3g). When examining the pRSK–pS6 axis, we found that neighbourhoods with high pMTOR abundance cluster separately within the same dose group (Fig. S9e). Although pMTOR abundance generally scales with increasing EGF dose, a fraction of cells already display high pMTOR levels at intermediate doses. This abundance is associated with a much stronger pRSK–pS6 correlation in these neighbourhoods despite identical, moderate external stimulation. Finally, at high EGF doses (20–35 ng/ml), the differential abundance of pS6 itself emerges as the dominant predictor of correlation strength (Fig. 3g).

Grouping these individual pairwise interactions with the consensus graph (step 4) results in broader, multi-feature sets (Fig. S6d). Many of the local correlation patterns identified in the analysis above are consolidated into distinct feature sets. For example, core components downstream of pEGFR — including pRSK, pMEK, pERK, and pGSK3B — are grouped into a single feature set. Similarly, pEGFR is grouped with pMEK and Cyclin B, while pERK is mapped alongside trafficking and endocytic proteins, Sec13 and Dynamin.

### LoCo detects correlations associated with haematopoietic differentiation in scRNA-seq data

To explore the broader applicability of LoCo, we applied it to a dataset of 180,000 cells profiled with single-cell RNA-sequencing (scRNA-seq) during haematopoietic differentiation [29]. Correlations between transcripts tend to be much weaker than between proteins [40], and scRNA-seq data are sparse, noisy, and many genes are detected at low counts [41], making it challenging to calculate correlations in scRNA-seq data. In this analysis we therefore focused on the lineages that show the highest variation in gene expression: B-cells (B), neutrophils (Neu), and erythrocytes (Ery) (Fig. 4a). We ran LoCo and filtered feature pairs with significant local correlations to ensure robustness of the detected correlations (Methods, scRNA-seq analysis).

**Figure 4:**
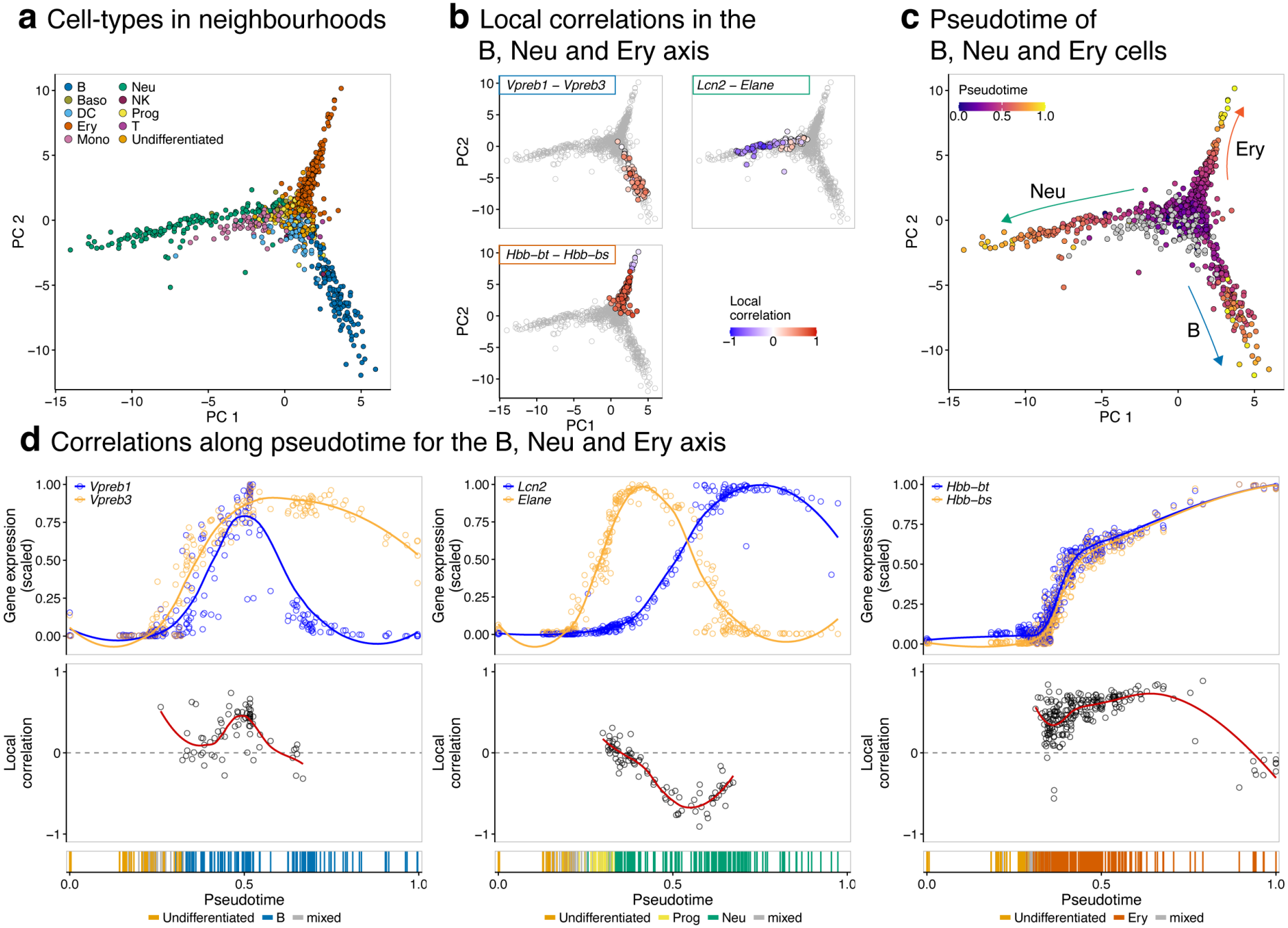
LoCo captures local correlation in scRNA-seq data. **(a)** PCA plot of all cell types. **(b)** Neighbourhoods of LoCo are plotted on the PCA plot. For the B-cell (B), neutrophil (Neu), and erythrocyte (Ery) lineage we show the feature pair with the lowest Laplacian score among the 5 pairs with the highest absolute local correlation in the specific cell type (Fig. S11). Grey circles show neighbourhoods with undefined correlations due to too little variation in gene counts. **(c)** Pseudotime of the neighbourhoods along the three lineages (B, Neu, Ery). **(d)** Gene expression (min-max scaled) and correlations between the feature pairs of (b) in each neighbourhood along pseudotime. Smoothed trend lines show the change of gene expression and correlation along pseudotime. The bars above show the most abundant cell type in every neighbourhood if more than 50% of its cells belonged to one cell type. Otherwise the neighbourhood is annotated as mixed.

The resulting local correlations were highly localized in specific cell types, like *Vpreb1*–*Vpreb3* in B-cells, *Lcn2*–*Elane* in neutrophils or *Hbb-bt*–*Hbb-bs* in erythrocytes (Fig. 4b). These correlations had the lowest Laplacian score among the 5 pairs with the highest absolute local correlation in the specific cell type (Fig. S11). While most correlations were picked up when calculating correlations across all cells without neighbourhoods, negative correlations that were specific for certain cell-types, such as *Lcn2*–*Elane* and *Lcn2*–*Prtn3*, were only picked up by LoCo (Fig. S10d, e). Furthermore, LoCo identified that within cell types, some correlations are strongest in *specific regions* of the differentiation trajectory. For example *Lcn2*–*Elane* or *S100a8*–*S100a9* correlate most strongly in the middle of the neutrophil differentiation axis (Fig. S11a). To more systematically investigate how correlations change during differentiation, we ordered cells along pseudotime, and calculated the mean pseudotime for each neighbourhood across trajectories (Fig. 4c,d). The recovered feature pairs reflect known programmes during haematopoietic differentiation. For instance, in the neutrophil trajectory we see correlations between genes that are upregulated together at different stages during neutrophil differentiation, such as *Elane*–*Prtn3* in early states, or *S100a8*–*S100a9* in later stages [42] (Fig. S11a). LoCo additionally finds negative correlations between markers of consecutive stages. *Elane* and *Prtn3* are early-stage genes that both correlate negatively halfway through the pseudotime trajectory with genes that are activated later in the trajectory, like the secondary granule gene *Lcn2* [43]. The B-cell trajectory shows correlations between genes encoding components of the pre-B-cell receptor [44, 45] (Fig. S11b), and the erythrocyte trajectory shows numerous positive correlations between globin genes that are involved in erythrocyte maturation [46] (Fig. S11c). LoCo also identified negative correlations of genes associated with erythrocyte maturation like *Car2* with *H2afy*. A switch in the isoform of *H2afy* has previously been linked to erythrocyte differentiation [47].

Next, we wanted to see if we could use local correlation between gene pairs to identify larger co-regulated gene programs. To this end, we focussed on the neutrophil trajectory, and built a gene correlation network with genes as nodes and local correlations recovered by LoCo as edges (Fig. 5a). To avoid over-weighting edges driven by only a few outlier neighbourhoods while preserving strong local signals, we weighted each edge by the 90th percentile of the absolute local correlation values. We then performed Leiden clustering on this graph to group genes into modules of locally correlated features (Fig. 5a). Cluster L1 contains many genes describing a progenitor programme such as *Cd34* [29], L2 consists of many secondary and tertiary granule genes like *Ltf, Camp, Lcn2, Ngp, Mmp8, Itgb2* and neutrophil maturation genes like *S100a8, S100a9, S100a6, Anxa1* [42]. L3 is a mixed set with genes that have been associated with different cell types like monocyte (*Irf8, F13a1*) or lymphoid genes (*Ighm*) that are mainly present in progenitors and reflect mixed-lineage genes that are switched off towards the neutrophil fate [29, 48]. L4 forms the primary granule programme, including genes like *Mpo, Elane, Prtn3, Ctsg* [42, 49].

**Figure 5:**
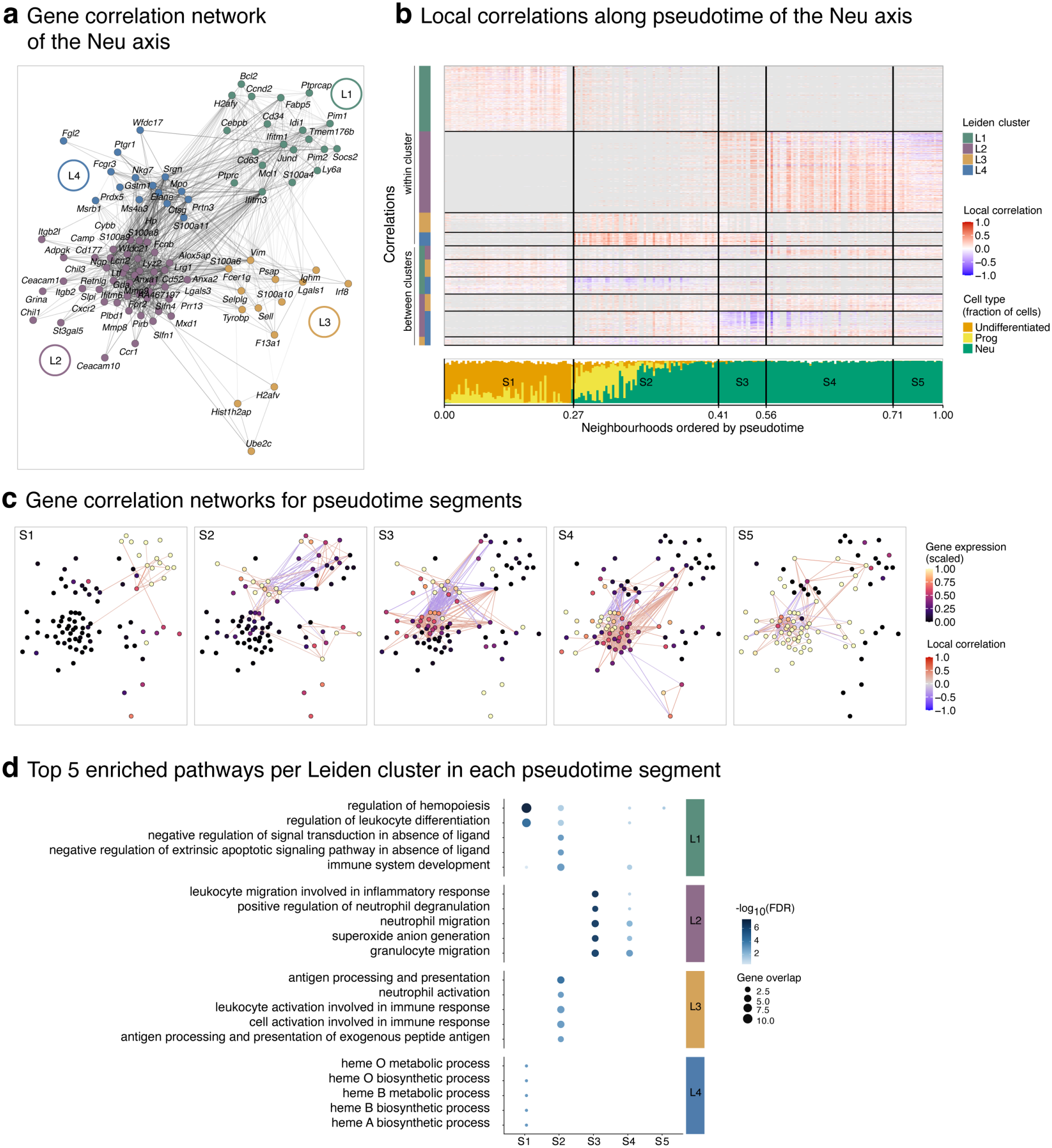
Local correlations during neutrophil differentiation. **(a)** Correlation network constructed from local correlations along the Neu axis. Nodes are coloured according to their Leiden clustering assignments on the graph. Edges are weighted by the 90th percentile of the correlation strengths between each pair of features across pseudotime and coloured according to their corresponding edge weights. **(b)** Local correlations along the pseudotime of the Neu differentiation axis. Every row shows correlations of a significant feature pair and columns are neighbourhoods ordered along the pseudotime. Black horizontal lines group correlations of within-cluster feature pairs (same Leiden cluster) and correlations of between-cluster pairs (different Leiden clusters). Vertical black lines show segments along the pseudotime with little variation in local correlations. The bottom panel shows the fractions of undifferentiated, progenitor, and neutrophil cells in each neighbourhood. The left vertical bar shows for each correlated feature pair the cluster origin of both genes. **(c)** Correlation networks for each pseudotime state. We included edges with a mean local correlation magnitude of at least 0.2 for each pseudotime segment (S1–S5). Genes are coloured according to their mean expression (min-max scaled) in that state and edges according to the average correlation between genes in the segment. **(d)** Functional enrichment of top pathways across pseudotime segments for Leiden clusters. Dot size indicates gene overlap and colour shows − log_10_ (FDR).

To analyse how these gene sets change during neutrophil differentiation, we grouped neighbourhoods into five contiguous segments (S1–S5) along the pseudotime axis with minimal within-segment variation in correlation (Methods, scRNA-seq analysis). The first pseudotime segment S1 contains mostly neighbourhoods with undifferentiated cells with weak correlations in the cluster L1, S2 contains progenitors and neutrophils with correlations in cluster L4 and the last three segments contain mainly neutrophils with correlations in cluster L2 (Fig. 5b). We then analysed how the gene network, as represented by the local correlations, evolves over pseudotime (Fig. 5c). In S1, genes of cluster L1 (progenitor programme) are highly expressed and weakly correlate to each other. Then, during S2, genes of the primary granule programme (L4) are activated. We see strong, positive correlations between genes within L4, and negative correlations between genes of L1 and L4 as the genes from L1 are switched off while genes from L4 are upregulated. In S3 a similar trend is present, with the onset of upregulation of some genes of L2, we see a switch of the gene programme from L4 genes to L2 genes and strong negative correlations between genes of the two programmes. During S4, the L2 genes strongly correlate with each other as they are upregulated leading to high expression of L2 genes in S5 and a weakening of their correlations.

To characterize the biological processes of the gene sets, we performed pathway enrichment analysis for all Leiden clusters (L1–L4) within each pseudotime segment (S1–S5). This revealed distinct functional programmes consistent with changes in cellular identity and function along the differentiation trajectory (Fig. 5d). Enrichment for haem biosynthesis and metabolism in L4, together with haematopoietic regulation and leukocyte differentiation in L1, was consistent with the presence of early haematopoietic-associated programmes. L1 also exhibited enrichment for TNFα signalling via NF-κB, suggesting the involvement of inflammatory signalling during differentiation. In contrast, L2 showed pronounced enrichment for myeloid leukocyte migration and chemotaxis, particularly in S5, consistent with the acquisition of migratory functions associated with neutrophil maturation. L3 was enriched for defence responses to bacteria, antigen processing and presentation, and fibrin clot dissolution, suggesting additional functional specialization associated with host defence. These findings are consistent with established models of granulopoiesis, in which haematopoietic progenitors progressively acquire specialized migratory and antimicrobial functions during neutrophil differentiation [42, 50, 51]. Collectively, the enrichment patterns support the biological relevance of the Leiden clusters and reveal a transition from early haematopoietic-associated programmes towards migratory and immune effector functions along the inferred neutrophil differentiation trajectory.

## Discussion

We developed LoCo to address the limitations of clustering-based approaches when studying correlations between features in single-cell data, particularly when cellular states are continuous. Traditional methods rely on discrete partitioning, which frequently disrupts or obscures continuous cell-state transitions. LoCo replaces these rigid boundaries with a local, neighbourhood-based framework similar as Milo does for differential cell type abundances [21], allowing users to resolve correlation structures at customizable granularity. It then uses the Laplacian score to prioritize correlations that vary smoothly across the single-cell space while exhibiting large global variation. This approach enhances the detection of context-dependent molecular relationships, providing a clearer view of biological programmes such as signalling or cell differentiation. For example, LoCo captured variation in local correlations between proteins in the MAPK pathway.

The method most closely related to LoCo is scHOT [27], which tests whether gene correlations shift along a pseudotime ordering or across physical space, and evaluates significance by permuting cells to account for sampling noise within each window. LoCo does not rely on a predefined ordering and constructs neighbourhoods directly from the single-cell data, picks up local correlations across any part of that space and can afterwards be related to pseudotime ordering of cells. scHOT was originally applied to genes with stable mean expression to disentangle correlation shifts independent of expression changes, whereas LoCo uses the Laplacian score to highlight correlations that vary substantially yet smoothly across the state space. This way LoCo identifies co-regulated programmes that switch on or off together, even when part of the signal reflects shifts in expression rather than direct coupling. In practice, scHOT fits targeted tests of chosen gene pairs along a known trajectory, while LoCo provides a framework for an efficient and unbiased screen for local correlations across the whole dataset.

LoCo is primarily a computational tool for efficient identification of local correlations across neighbourhoods and filtering these using the Laplacian score. However, interpreting the resulting correlations still requires downstream analysis. For example, local correlation patterns can be integrated with pseudotime analysis or clustering to study how correlations relate to cellular trajectories, states, or subpopulations. Using LoCo, we demonstrate that correlations in the MAPK pathway shift continuously throughout this single-cell landscape depending on the pathway stimulation. Such localized dependencies can be easily masked in a standard global correlation analysis. By grouping biologically similar cells into local neighbourhoods, LoCo reveals that EGF signalling does not propagate uniformly through downstream networks. Instead, signal transmission is highly context-dependent, suggesting that a threshold may need to be overcome before the signal can propagate downstream. Early kinetic simulations have previously shown that MAPK cascade dynamics — such as duration and amplitude — are controlled by complex feedback regulations [52]. Our findings align with recent mass spectrometry-based phosphoproteomics [53], which indicated that molecular targets downstream of ERK possess distinct, variable activation thresholds rather than a uniform response. Furthermore, we observed high correlation variability (e.g., from a correlation of 0.0 to 0.6 between pEGFR–pMEK at intermediate EGF doses of 5–15 ng/ml) (Fig. 3f). Neighbourhoods in this dose-range with low pEGFR–pMEK correlation are characterized by significantly elevated pAKT levels (Fig. 3g), suggesting that the signal could be diverted through the parallel PI3K/AKT axis. LoCo makes it possible to observe these context-dependent correlation patterns and study how features influence correlations across the single-cell space to derive further hypotheses about the signalling biology.

scRNA-seq data contain many genes and are noisy, with many zero counts. In these data, LoCo mainly detected correlations between gene sets that were up- or downregulated together. These correlations should be interpreted with care, as they mostly reflect co-occurrence of gene expression rather than causal interactions. Nevertheless, these local correlation patterns can reveal gene modules that are co-activated or form opposing transcriptional programmes, providing insight into how and when gene sets change together across cellular states. Rather than asking which genes are expressed at the same time, LoCo allows us to ask which genes are activated or repressed together. These correlation patterns often precede the up- or downregulation of genes. Strong negative correlations, for example, often coincides with the downregulation of one gene set and the upregulation of another, like in the pseudotime segment S3 where cluster L4 is turned off and cluster L2 is turned on (Fig. 5c). Similarly, strong positive correlations can signal the ongoing upregulation of gene sets like L2 in segment S4. LoCo thus complements co-expression analyses by showing how genes change together or in opposition during cellular processes.

As with any covariance-based approach, LoCo requires care during data preprocessing. Standard single-cell normalization pipelines can introduce spurious correlations and distort the underlying covariance structure of the dataset [54]. To partially counteract this risk, LoCo employs Spearman rank correlation as its default metric — reducing sensitivity to expression outliers — and reduces spurious correlations by only retaining correlated feature pairs above a threshold. LoCo can also restrict the analysis to neighbourhoods where at least a certain fraction of cells shows non-zero counts. This can be especially helpful for scRNA-seq data, with often contains many drop-outs. Nevertheless, it is critical that users ensure their initial data transformations accurately preserve true biological variance.

While LoCo provides a flexible framework for single-cell correlation analysis, its utility is inherently constrained by how the underlying high-dimensional space is constructed. Because local correlations are resolved strictly within nearest-neighbour cell groups, the selected features must accurately describe the cellular landscape. Furthermore, LoCo requires sufficient variation of correlated features in regions where the state-defining features remain invariant enough to group cells into a neighbourhood. Therefore, whether a correlation is detectable also depends on the neighbourhood size.

If prior biological knowledge is available, users can group features into cell-state markers (such as cell-cycle phase, treatment effects, or lineage drivers) and correlation markers. LoCo then creates neighbourhoods only based on the cell-state features and evaluates correlations only across the correlation markers. This separation enables targeted detection of local correlation patterns within a specific biological context. Additionally, it is also possible to use a low-dimensional embedding, like the top principal components from a PCA, to create the neighbourhoods, and subsequently evaluate correlations between the original features across these neighbourhoods. This targeted decoupling offers a conceptual strategy to design the single-cell space with prior knowledge or when many features render distances in the high-dimensional space less informative.

For a dataset comprising 28 markers and approximately 118,000 cells, LoCo requires less than 11 seconds and less than 31 MB of memory on a standard laptop with 5 threads. For larger high-dimensional datasets, LoCo can be run easily with more threads on servers or features can be subset to focus on highly variable features. For example, LoCo can process large datasets with more than 180,000 cells using the top 2,000 most variable genes in less than 10 minutes on a standard laptop Fig. S1. LoCo uses *k*-d trees to rapidly create neighbourhoods. While *k*-d trees index large datasets with many cells exceptionally well, their query efficiency is highly sensitive to the number of features. With more than a few dozen features, the tree can no longer prune branches efficiently, and the query time grows from logarithmic (*O*(log *N_c_*)) towards linear (*O*(*N_c_*)) in the number of cells *N_c_*. To mitigate this dimensional scaling bottleneck, users have the option to construct the neighbourhood space using low-dimensional embeddings, such as the top principal components, before letting LoCo evaluate the correlations across the original, full-feature space.

In conclusion, LoCo provides a way to study correlations in single-cell data without relying on discrete clusters. Instead, it examines how relationships between features vary across local neighbourhoods. This allows LoCo to identify context-dependent patterns of co-variation that may be missed by global correlation analysis or clustering-based approaches, offering further insight into how molecular relationships differ between cellular states.

## Code Availability

The LoCo software is written in C++ and is available under the GPL-3.0 license at https://github.com/tstohn/LoCo. LoCo is available as an R package or can be compiled as a standalone tool.

## Supplementary Information

### Runtime and memory usage of LoCo

To evaluate the computational scalability of LoCo, we benchmarked execution runtime and peak memory usage on a larger scRNA-seq dataset with more than 25,000 genes and 180,000 cells. To assess computational performance, we executed the LoCo R package across all cells using the 500 and 2,000 most highly variable genes. LoCo was run with a correlation threshold of 0.5 and a neighbourhood size of 100 cells, and parallelized across five threads on a standard MacBook.

LoCo handles datasets with large feature sets and efficiently calculates and scores correlations between hundreds to two thousand features across almost two thousand neighbourhoods. The bottleneck in the calculation (in which LoCo spends more than 90% of the time) is the creation of the neighbourhood-graph, which requires efficient calculation of cell-cell distances. Even for these large datasets LoCo finishes in less than 10 minutes with up to 7GB of RAM. These results indicate that LoCo efficiently handles high-dimensional single-cell datasets on standard computing environments (Fig. S1).

### Effect of number of neighbourhoods on LoCo

We ran LoCo on the simulated data to evaluate the recovery rate as a function of both neighbourhood size (*k*) and the total number of neighbourhoods (Fig. S4c,d). LoCo reaches the highest precision at an intermediate range of neighbourhood size and number of neighbourhoods (Fig. S4c) while recall increases with the number of neighbourhoods, as more neighbourhoods make it more likely to pick up TP feature pairs (Fig. S4e). Too small neighbourhoods add noisy FP feature pairs whereas too large neighbourhoods only recover global correlations missing the TP local correlations (Fig. S4b). Few neighbourhoods miss many TP feature pairs since they sample the single-cell space too sparsely (Fig. S4e) and too many neighbourhoods increase the number of significant FP feature pairs by artificially smoothing the distribution of correlations across the single-cell space since neighbourhoods share many cells (Fig. S4f). We therefore recommend tuning the granularity of correlation detection by adjusting only the neighbourhood size. LoCo accordingly samples approximately *N_c_*/*k* neighbourhoods (where *N_c_* is the total number of cells and *k* the neighbourhood size) to minimize overlap between neighbourhoods.

## Supplementary figures

**Figure S1:**
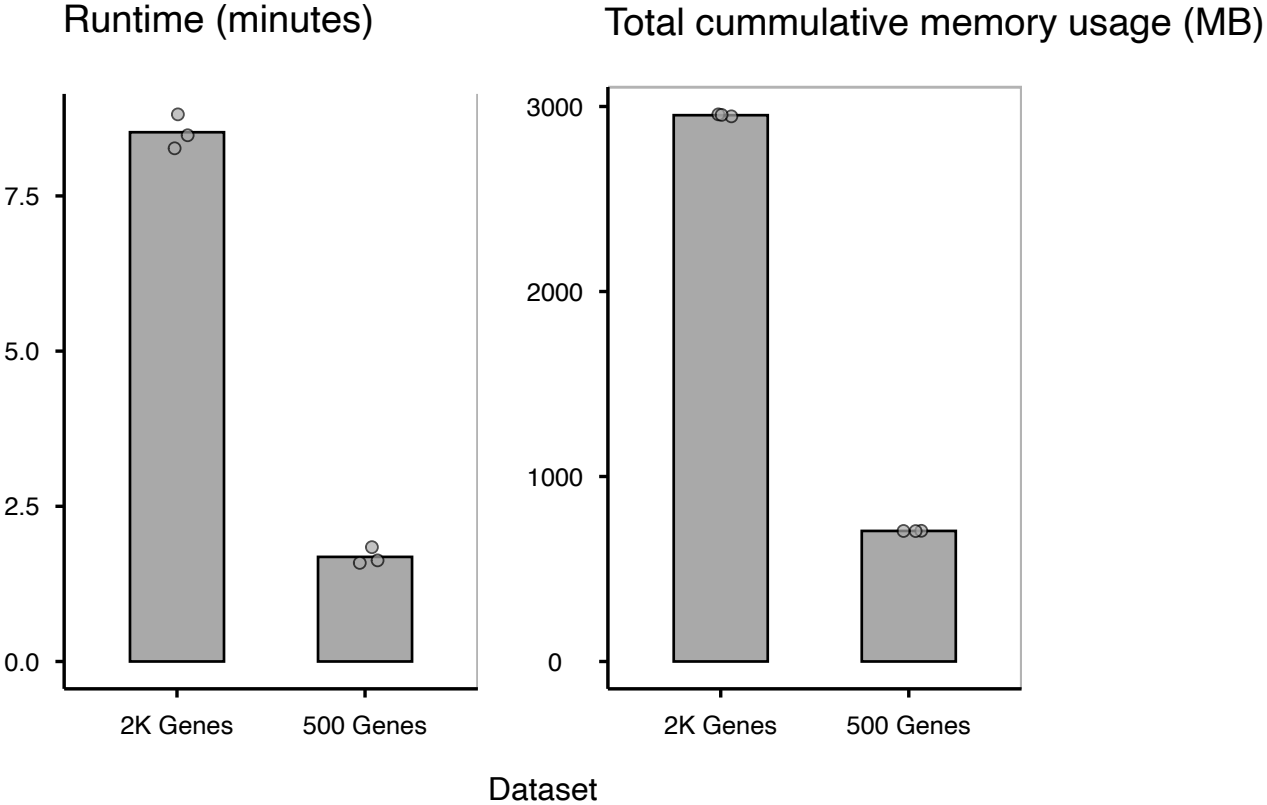
Runtime and peak memory usage of LoCo on a large scRNA-seq dataset: We ran LoCo on more than 180,000 cells with the top 500 and 2,000 most variable genes, repeated LoCo three times and measured runtime and peak memory usage.

**Figure S2:**
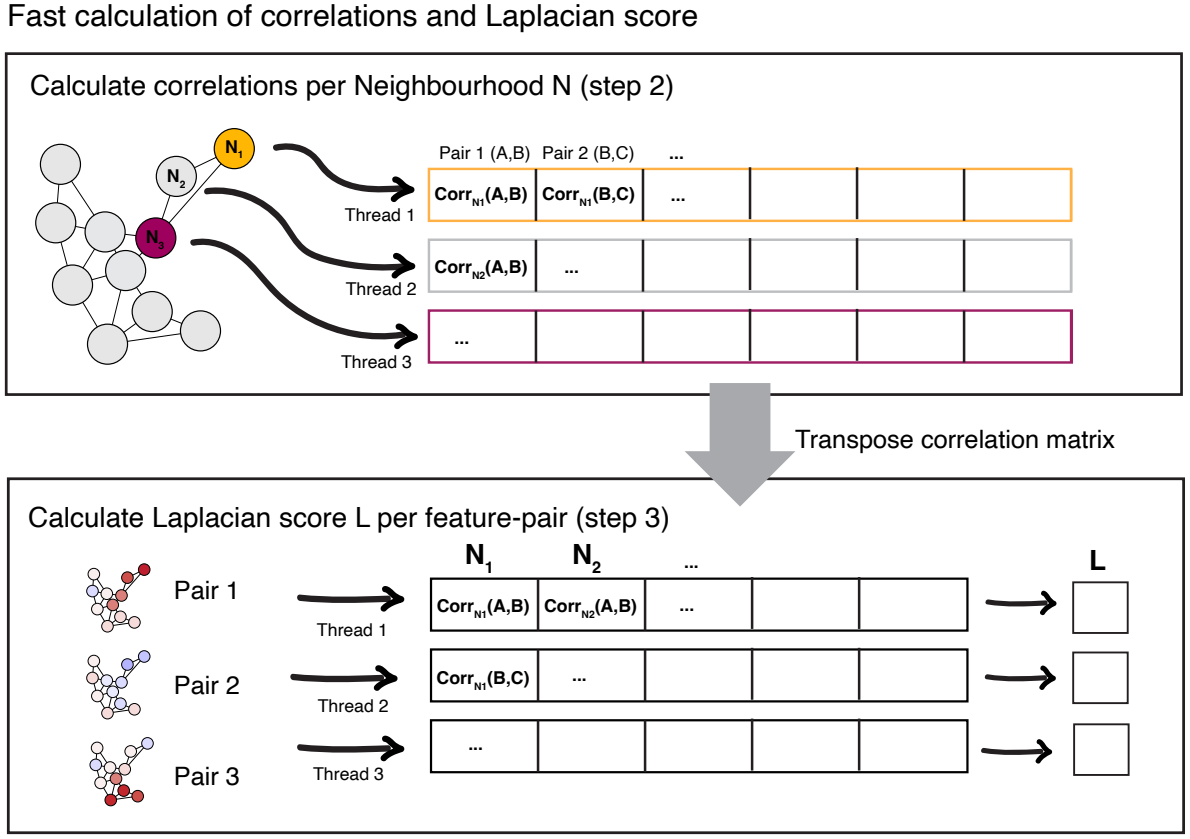
Step-dependent memory optimization of the LoCo pipeline: Parallelized neighbourhood-major layout maps independent threads to contiguous blocks of isolated memory per neighbourhood for fast thread-safe local pairwise correlation calculations. To calculate the Laplacian scores for feature-pairs across neighbourhoods LoCo switches to a pair-major layout to place the neighbourhood-specific correlations for any given feature pair contiguous in RAM. This allows for fast and parallel computation of neighbourhood specific correlations and their Laplacian scores.

**Figure S3:**
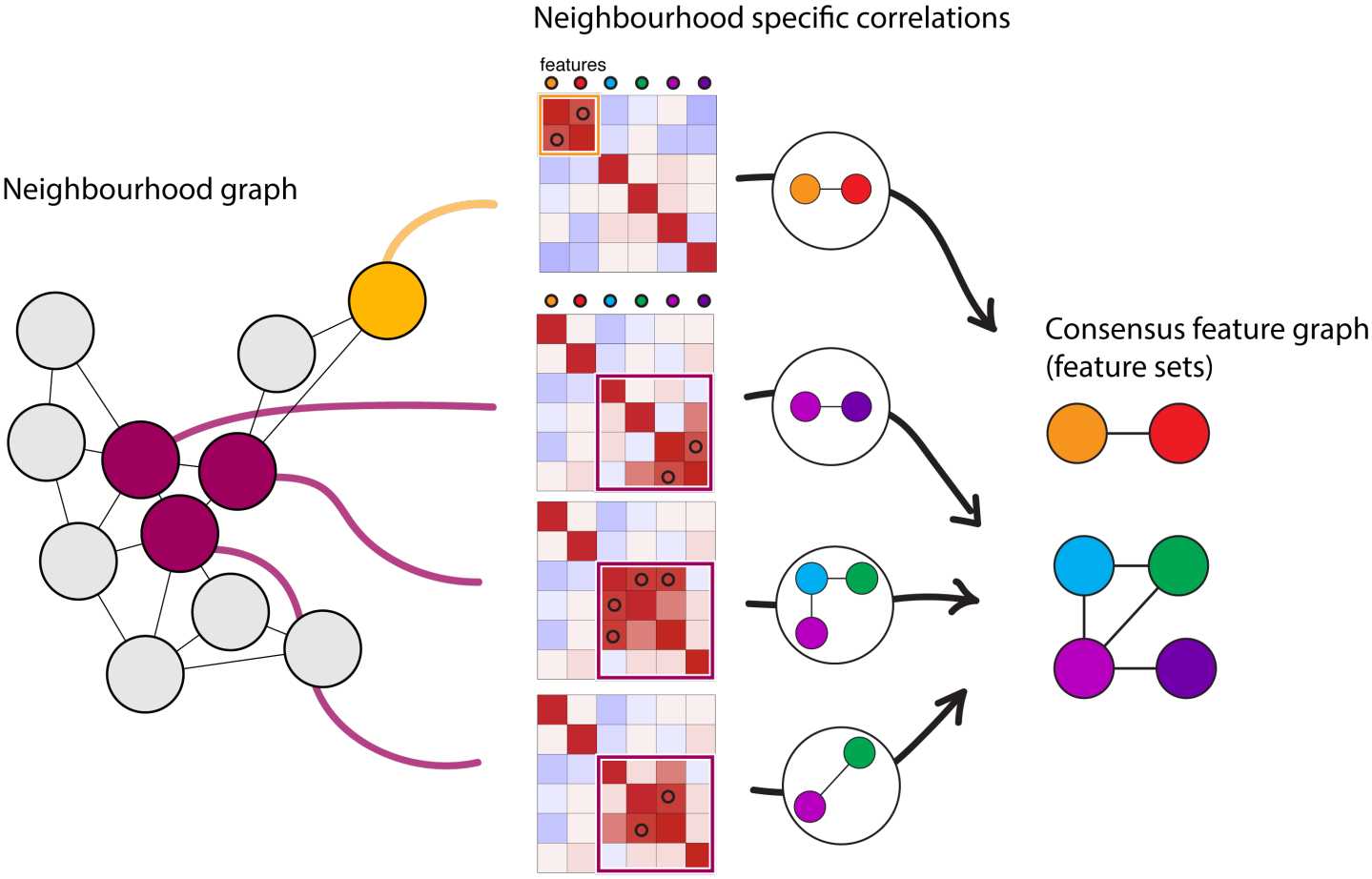
Optional detection of feature sets: In a last step (step 4) LoCo can optionally group correlated feature pairs into feature sets (Methods, LoCo:step4). LoCo then reports the feature sets in which each pair occurs alongside its Laplacian score. To that end LoCo creates a consensus feature graph. Every node in this graph is a feature (coloured nodes on the right) and edges are drawn between two features if the pair fulfils the filtering criteria of LoCo (minimum number of neighbourhoods - default 1% - have an absolute correlation value above the threshold - default 0.5) and has a significant Laplacian score. To create this consensus graph LoCo calculates all pairwise correlations in all neighbourhoods (left side) and filters the correlations as stated above. All remaining feature pairs are then used as edges in the consensus graph (right side). Finally, this feature graph can be filtered by different algorithms to detect subgraphs. LoCo can filter subgraphs as connected components, fully connected subgraphs (cliques) or subgraphs with a minimum degree (minimum number of edges per node).

**Figure S4:**
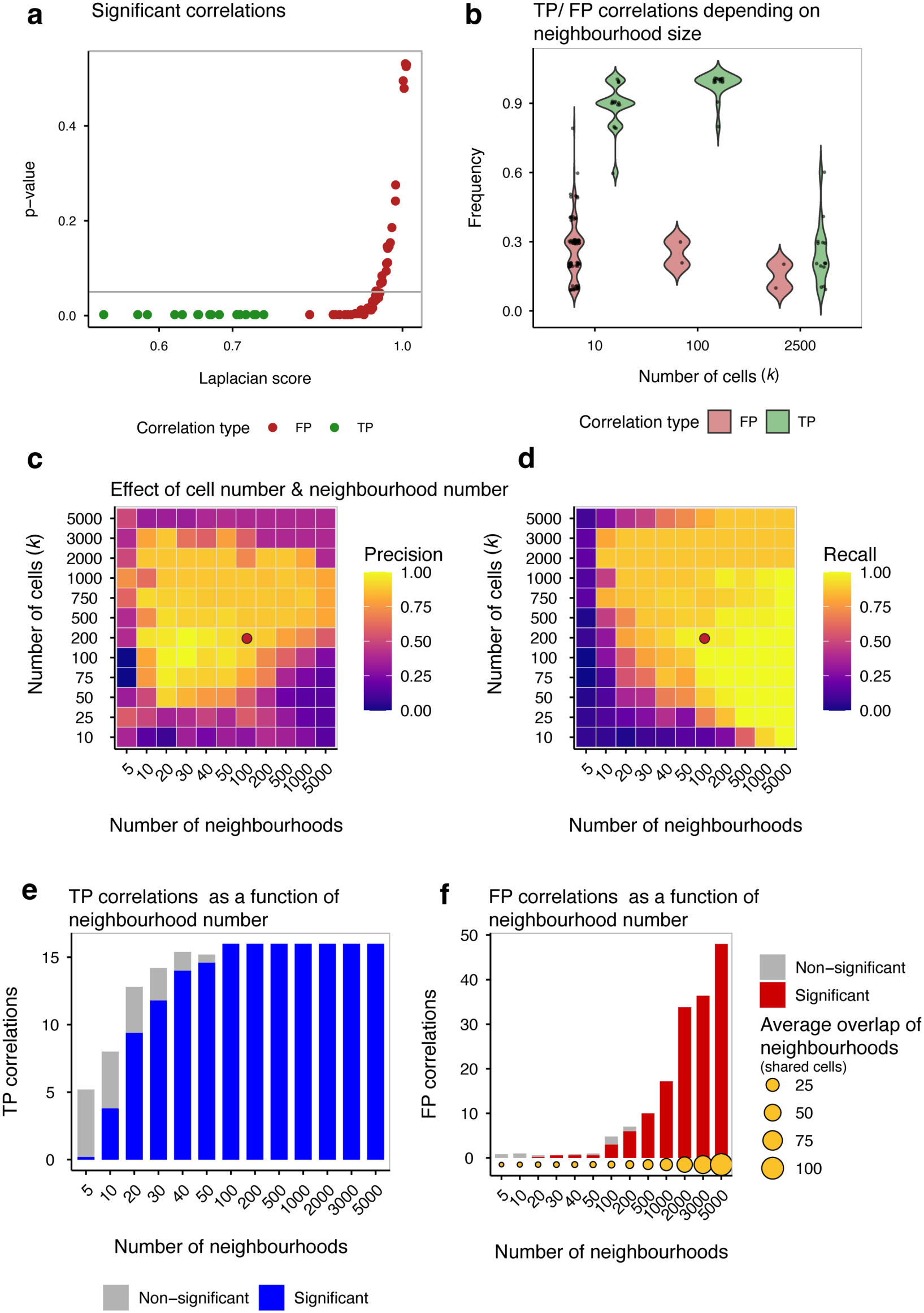
Effect of neighbourhood size and number of neighbourhoods on LoCo: **(a)** Scatter plot of identified correlated feature pairs. The Laplacian score (x-axis) is plotted against the p-value (y-axis) for all correlated pairs detected in the simulations (200 cells per neighbourhood with 100 neighbourhoods). True-positive (TP) local correlations from the three simulated programmes are shown in green, and false positives (FP) are shown in red. The grey line indicates the 0.05 p-value cutoff. **(b)** Frequencies of all detected significant true-positive and false-positive correlated feature pairs among 10 repeated runs of LoCo. We ran LoCo with neighbourhood sizes *k* (number of cells in neighbourhoods) of 10, 100 and 2,500 cells and the number of neighbourhoods was set automatically to *N_c_*/*k*, where *N_c_* is the number of cells in the simulated data. **(c)** Precision and **(d)** recall for various LoCo runs with different number of neighbourhoods and sizes of these neighbourhoods. The red point marks the combination of neighbourhood size and number that was used in the application of LoCo to simulated data (Results, Simulations). TP **(e)** and FP **(f)** correlation pairs for various LoCo runs with different numbers of neighbourhoods with a constant neighbourhood size of 100 cells per neighbourhood.

**Figure S5:**
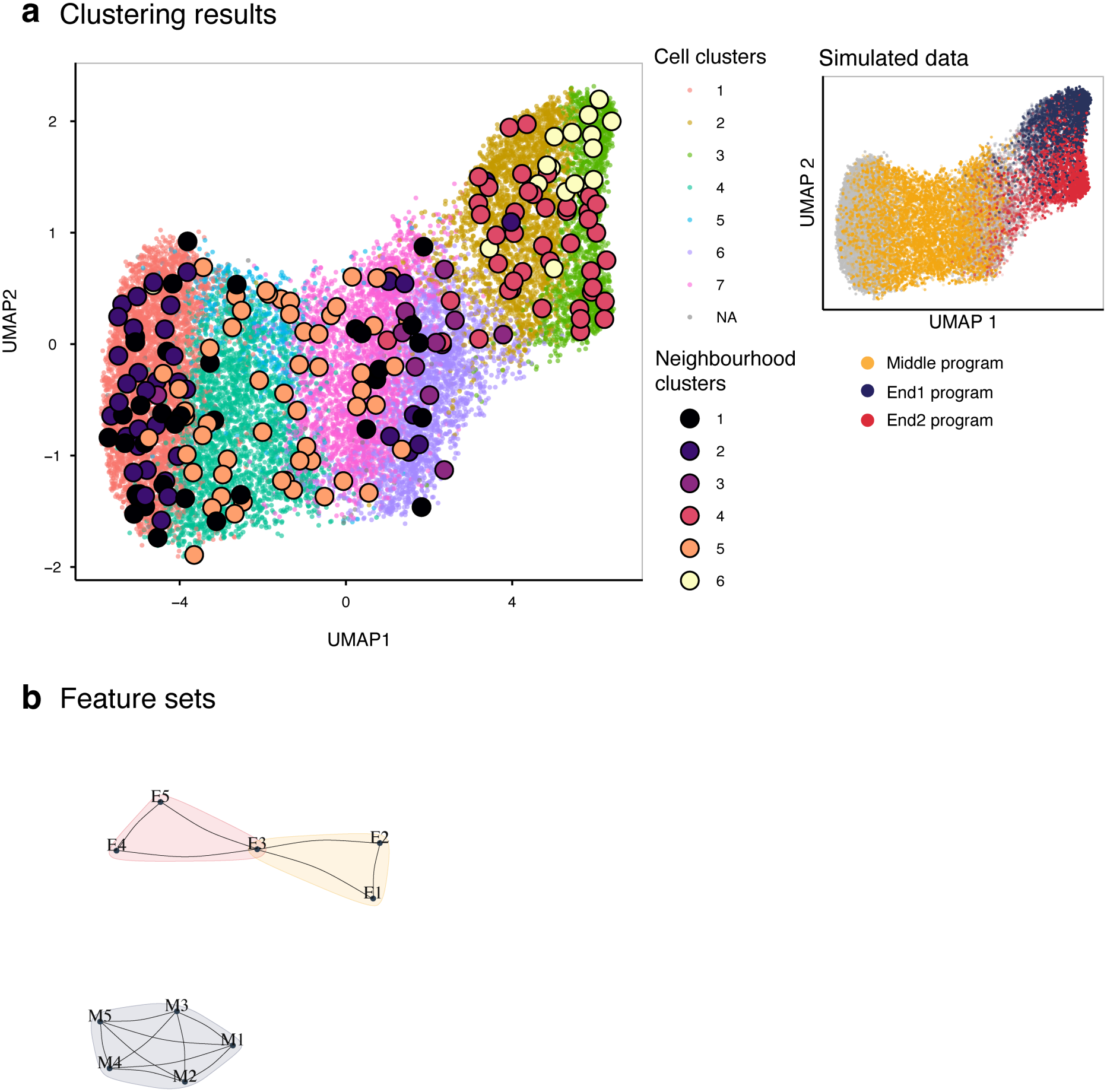
LoCo enhances detection of correlation-specific regions over standard clustering: **(a)** UMAP embedding of the simulated data with cells as small points and neighbourhoods as large points. Neighbourhoods were plotted at the UMAP coordinates of their central anchor cell. The simulated feature counts were z-scored and cells were clustered by Leiden clustering. Similarly, the neighbourhoods of the LoCo result were clustered by Leiden clustering using all significant correlations as input. Clustering the neighbourhoods on the feature pairs with significant Laplacian scores results in clusters that describe the regions with different correlations (yellow, red and blue regions) better than clustering cells on the count data. For comparison, the UMAP of the simulated data coloured by the activity of the simulated correlation programmes in each cell are plotted at the right. **(b)** Consensus graph of local correlations from the optional step 4 of LoCo with feature sets (coloured by the 3 programmes) discovered by LoCo with the clique-detection algorithm.

**Figure S6:**
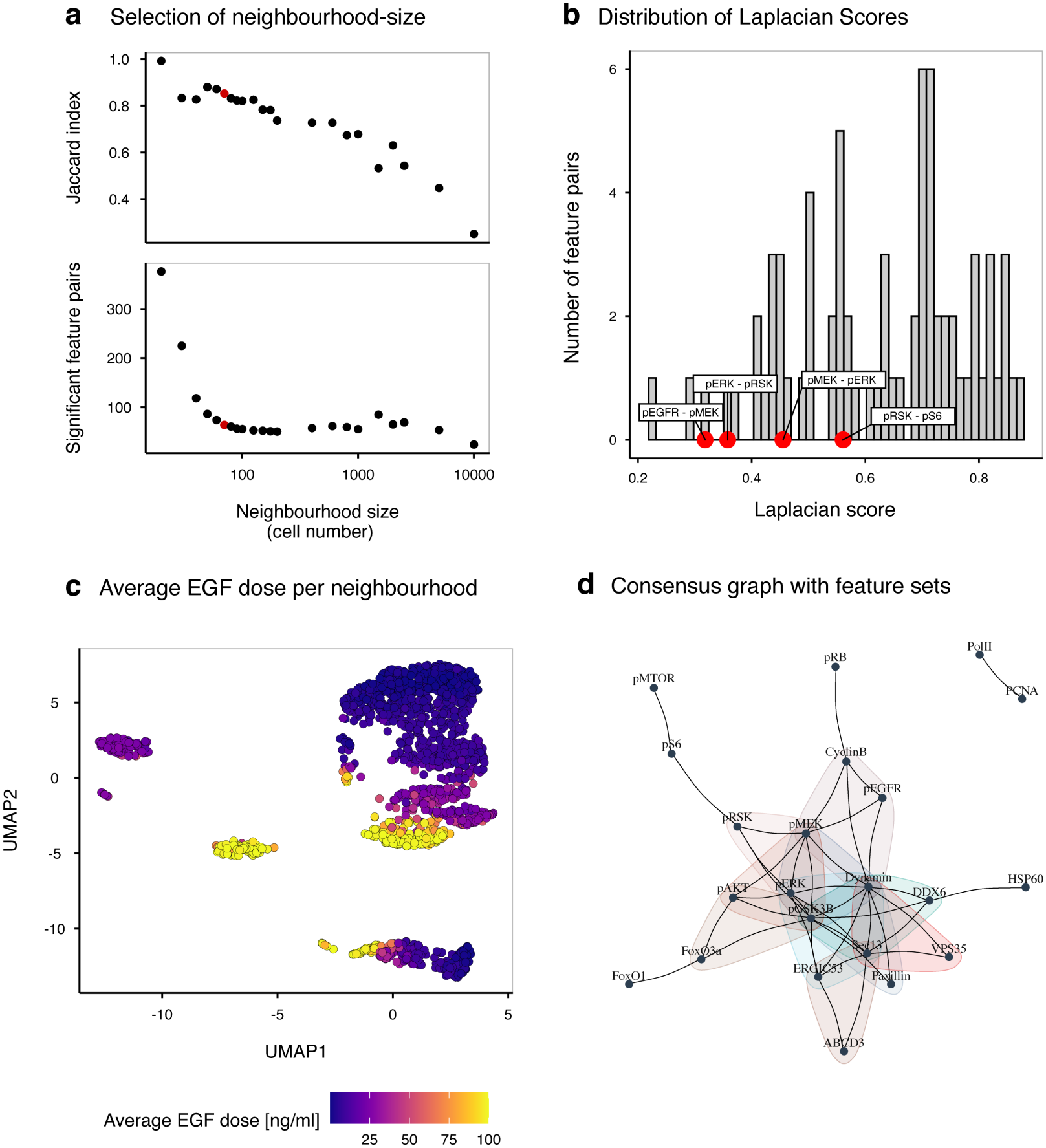
Application of LoCo to 4i data: **(a)** Jaccard index (average fraction of shared significant feature pairs between all pairs of 10 LoCo runs) and the number of detected significant feature pairs are plotted against the number of cells in the neighbourhoods. We finally ran LoCo with 70 cells per neighbourhood on the 4i data (Results), which is depicted by the red point. **(b)** Distribution of Laplacian scores for the results of LoCo. The correlation pairs downstream of pEGFR are marked by red dots and are among the ones with lowest Laplacian scores. **(c)** Every point represents a neighbourhood of LoCo for the analysis of the 4i data. Neighbourhoods are coloured by the average EGF dose across all cells within their respective neighbourhood. **(d)** Consensus graph of local correlations from the optional step 4 of LoCo with coloured feature sets discovered by LoCo with the clique-detection algorithm.

**Figure S7:**
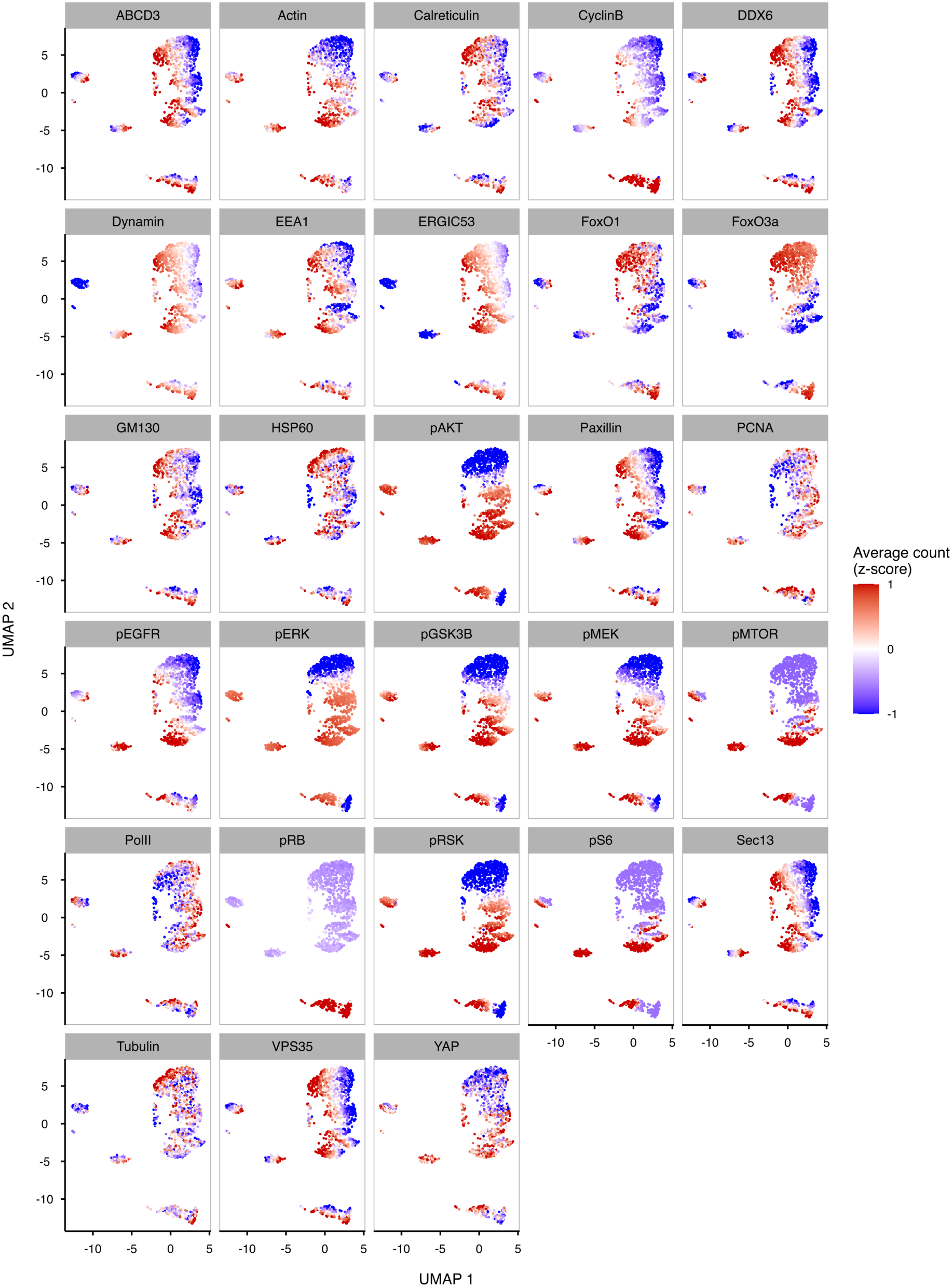
Average feature counts per neighbourhood: UMAP embedding of the neighbourhoods for the 4i data with EGF stimulation. Neighbourhoods are coloured by the average feature abundance across all cells within their respective neighbourhood. Averages are calculated on the z-scored feature counts.

**Figure S8:**
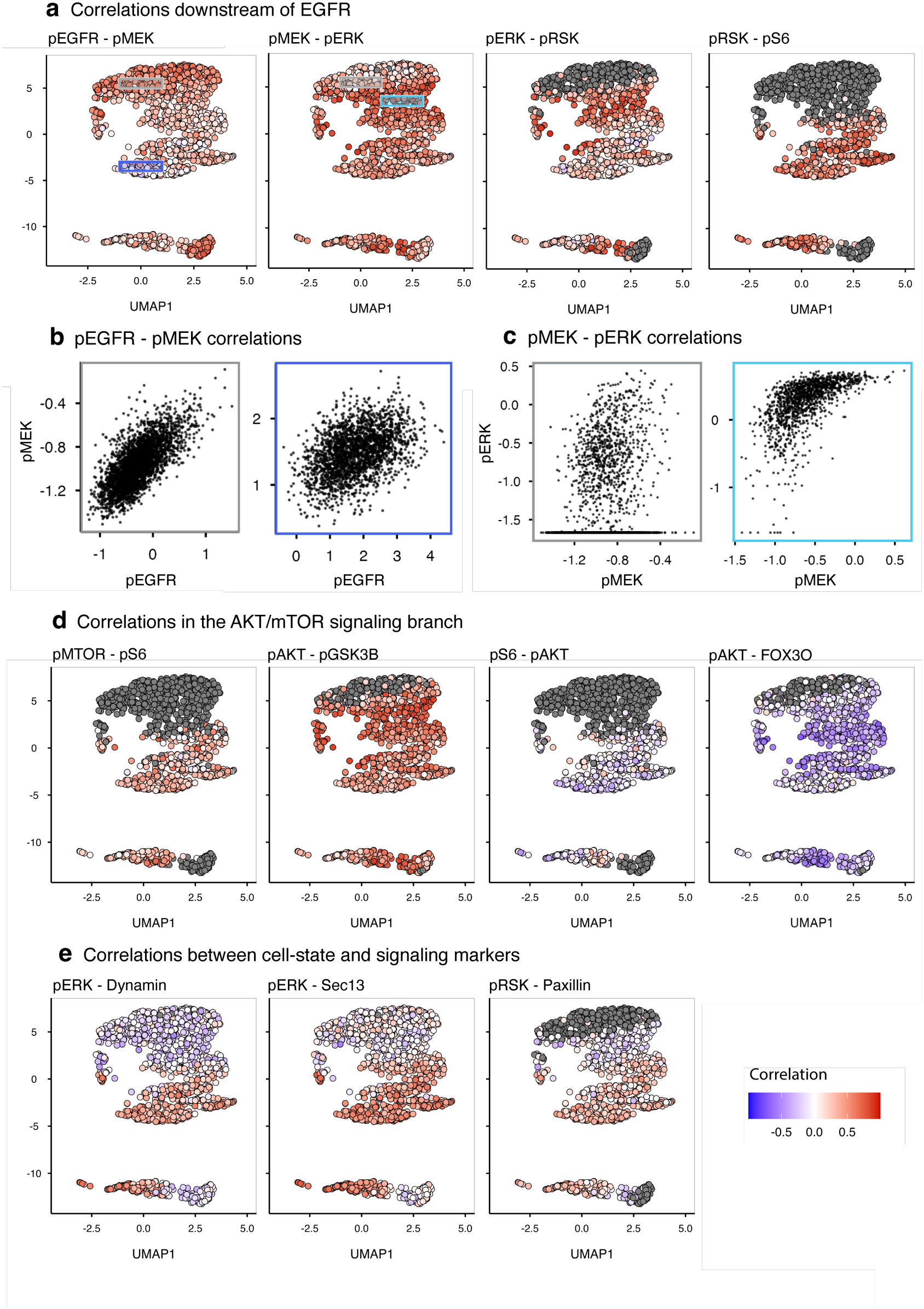
Correlations of feature-pairs on the UMAP embedding: **(a)** Correlations between interacting feature pairs downstream of pEGFR within all neighbourhoods. Neighbourhoods exhibiting low feature variance, resulting in undefined correlations, are coloured grey. Scatterplots of pEGFR–pMEK **(b)** and pMEK–pERK **(c)** with all cells in neighbourhoods that fall in the boxes depicted in a. **(d)** Neighbourhood specific correlations between features in the AKT/mTOR pathway. **(e)** Neighbourhood specific correlations between features of the EGFR pathway and cell-state features.

**Figure S9:**
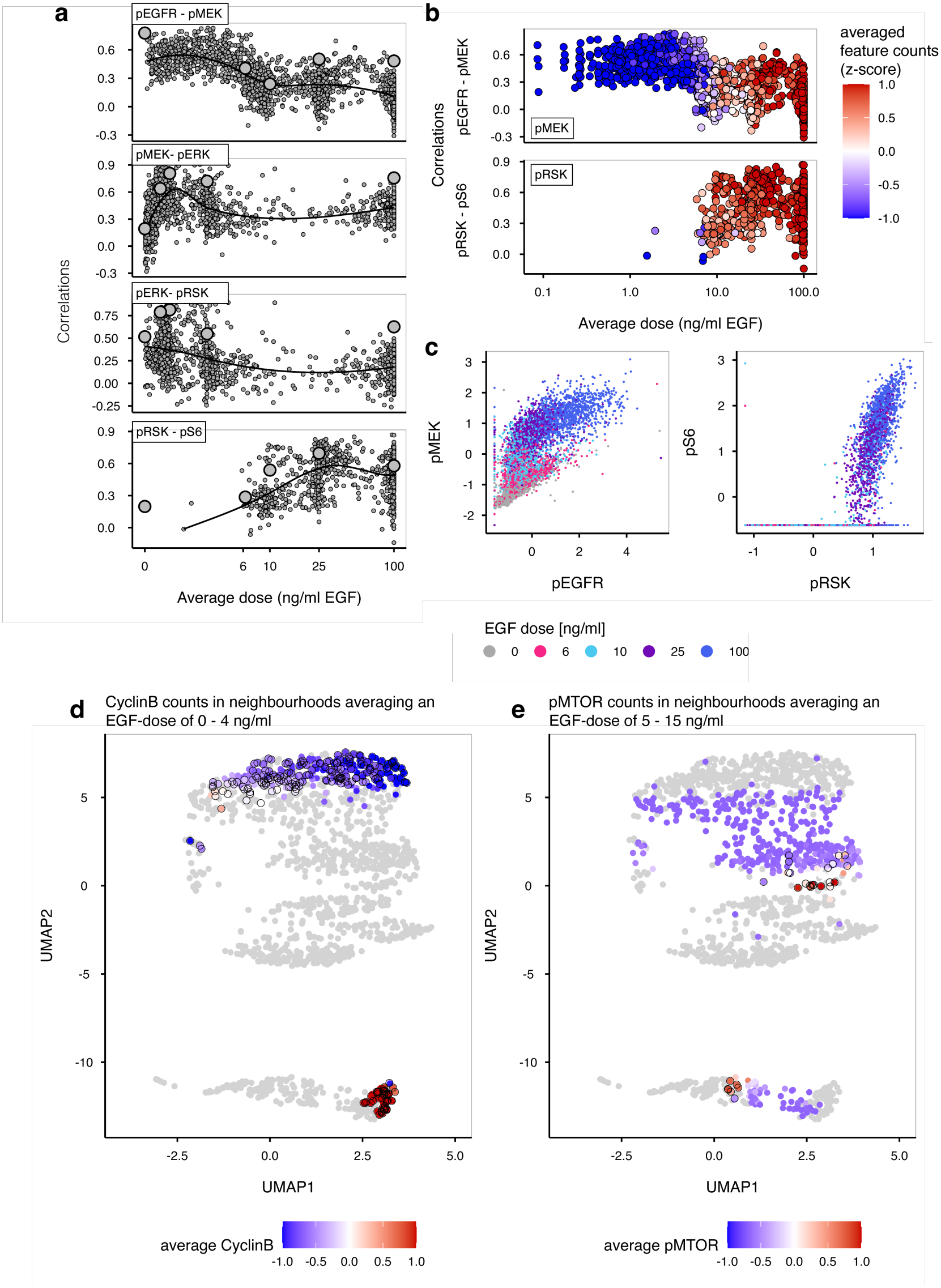
Correlations downstream of pEGFR along the gradient of EGF stimulation: **(a)** Correlations within neighbourhoods (small points) and cells grouped by the EGF dose (large points) are plotted against the EGF dose (for large points) or the average EGF dose for all cells within the neighbourhood (for small points). **(b)** Plots of a for pEGFR–pMEK and pRSK–pS6 coloured by average pMEK and pRSK abundances in the neighbourhoods. **(c)** Scatterplots of pEGFR–pMEK and pRSK–pS6 of a random subset of 10% of the cells coloured by their EGF-dose. **(d,e)** UMAPs of neighbourhoods with highlighted neighbourhoods that fall in distinct EGF-dose regions. Neighbourhoods are coloured by features that were detected to vary strongly between neighbourhoods with high and low correlation for pEGFR–pMEK (d) and pRSK–pS6 (e). Neighbourhoods with absolute correlation above 0.5 are marked by a black outer circle.

**Figure S10:**
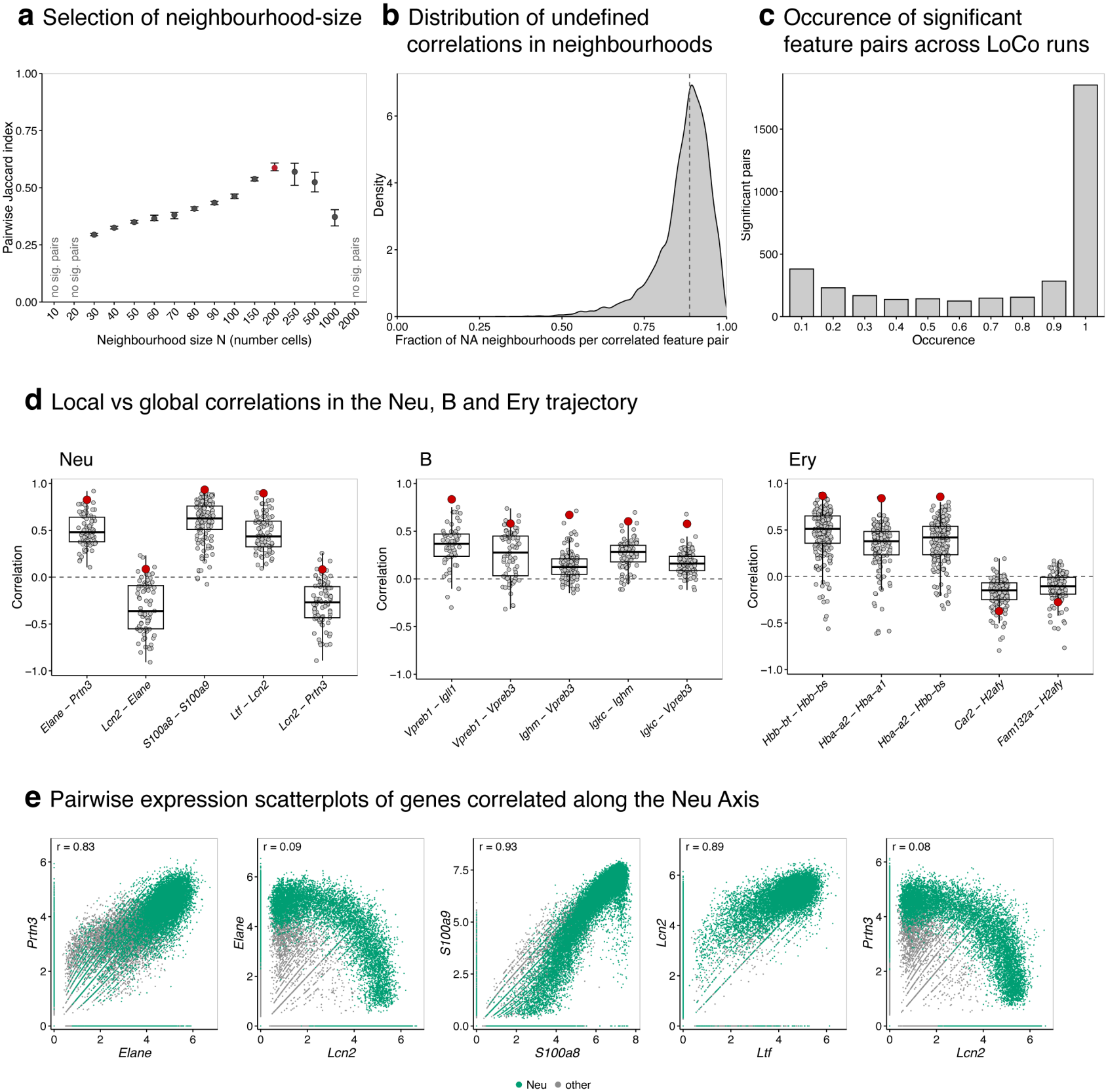
LoCo runs on scRNA-seq data: **(a)** We ran LoCo ten times with different neighbourhood sizes (numbers of cells per neighbourhood). We calculated all pairwise Jaccard indices between runs for the same neighbourhood size and depicted the average Jaccard index per neighbourhood size. The red dot depicts the finally chosen neighbourhood size for the scRNA-seq analysis. **(b)** Fraction of neighbourhoods for all detected feature pairs with undefined correlations due to no variation in the gene expression in the neighbourhood. **(c)** The number of significant feature pairs that were shared across the ten runs of LoCo. Most feature pairs are detected in all the runs. **(d)** Local correlations in every neighbourhood (grey) and global correlation across all cells of the dataset (red). Correlations are shown for the 5 feature pairs with the highest absolute local correlation in the Neu, B and Ery differentiation axis. **(e)** Scatterplots of the genes of the correlation pairs in d. Neutrophils are coloured in green.

**Figure S11:**
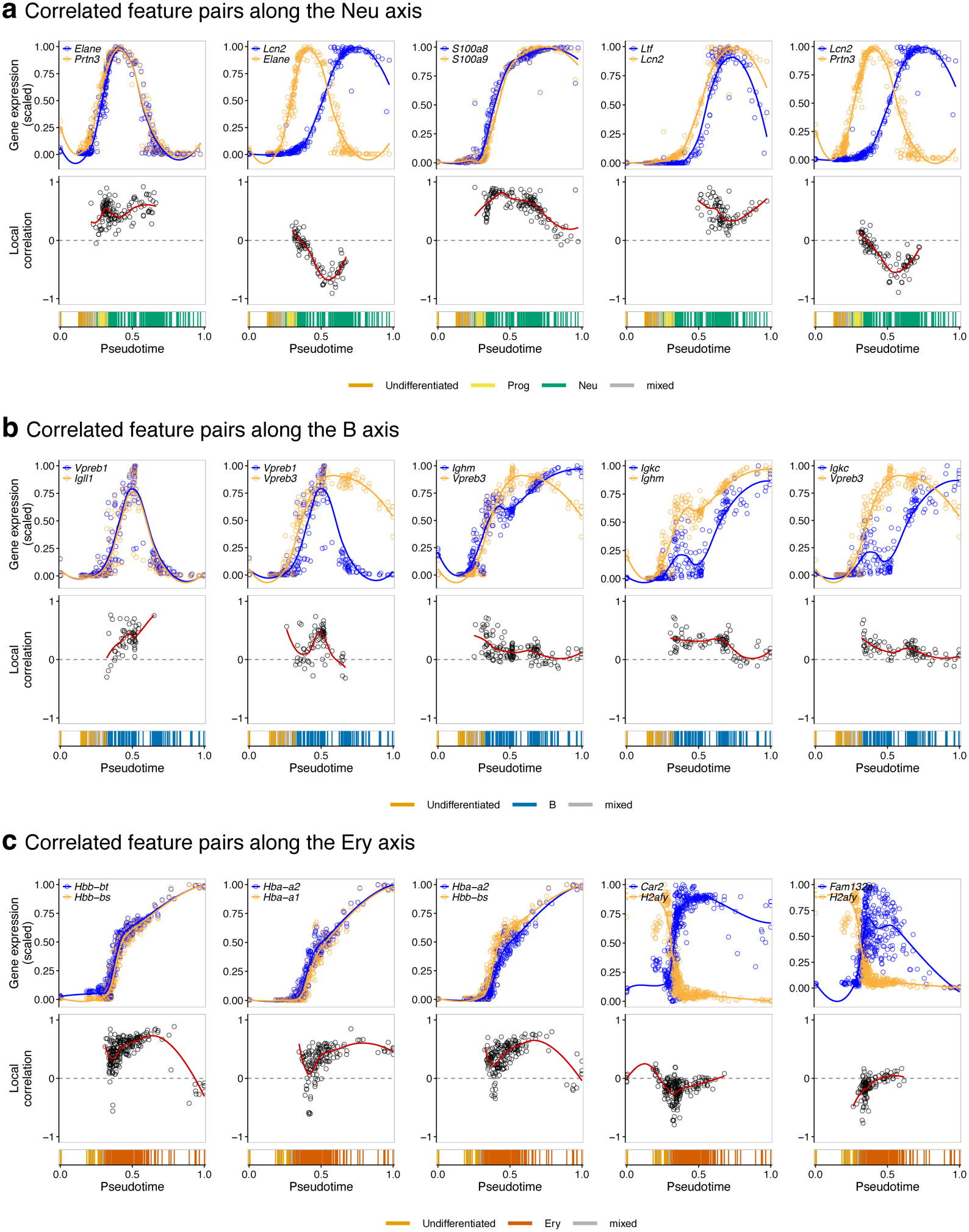
Top five local correlations across the B, Neu, and Ery differentiation axes: Figures for the 5 feature pairs with the highest absolute local correlation in the **(a)** Neu, **(b)** B and **(c)** Ery differentiation axis. The figures show the gene expression together with the correlations between these feature pairs along the pseudotime of the cell-type trajectory.

## References

1. Slavov, N. Learning from natural variation across the proteomes of single cells. PLoS Biology 20, e3001512 (2022).

2. Harris, B. D., Crow, M., Fischer, S. & Gillis, J. Single-cell co-expression analysis reveals that transcriptional modules are shared across cell types in the brain. Cell Systems 12, 748–756.e3 (2021).

3. Xu, H. et al. A novel graph-based k-partitioning approach improves the detection of gene-gene correlations by single-cell RNA sequencing. BMC Genomics 23, 35 (2022).

4. Krämer, N. et al. Cell-state specific drug-responses are associated with differences in signaling network wiring. Molecular & Cellular Proteomics, 101529 (2026).

5. Stohn, T., Eijl, R. v., Mulder, K. W., Wessels, L. F. & Bosdriesz, E. Reconstructing and comparing signal transduction networks from single cell protein quantification data. bioRxiv, 2024.03.29.587331 (2024).

6. Klein, A. M. et al. Droplet Barcoding for Single-Cell Transcriptomics Applied to Embryonic Stem Cells. Cell 161, 1187–1201 (2015).

7. Gutiérrez, P. A. & Elena, S. F. Single-cell RNA-sequencing data analysis reveals a highly correlated triphasic transcriptional response to SARS-CoV-2 infection. Communications Biology 5, 1302 (2022).

8. Mostafavi, S. et al. A molecular network of the aging human brain provides insights into the pathology and cognitive decline of Alzheimer’s disease. Nature Neuroscience 21, 811–819 (2018).

9. Leduc, A., Shipkovenska, G., Xu, Y., Franks, A. & Slavov, N. Principles of protein abundance regulation across single cells in a mammalian tissue (2025).

10. Budnik, B., Levy, E., Harmange, G. & Slavov, N. SCoPE-MS: mass spectrometry of single mammalian cells quantifies proteome heterogeneity during cell differentiation. Genome Biology 19, 161 (2018).

11. Leduc, A., Huffman, R. G., Cantlon, J., Khan, S. & Slavov, N. Exploring functional protein covariation across single cells using nPOP. Genome Biology 23, 261 (2022).

12. Krishnaswamy, S. et al. Conditional density-based analysis of T cell signaling in single-cell data. Science 346, 1250689 (2014).

13. Sufi, J. et al. Multiplexed single-cell analysis of organoid signaling networks. Nature Protocols 16, 4897–4918 (2021).

14. Opzoomer, J. W. et al. SIGNAL-seq: Multimodal Single-cell Inter- and Intra-cellular Signalling Analysis (2024).

15. Qin, X. et al. Cell-Type Specific Signalling Networks in Heterocellular Organoids. Nature methods 17, 335–342 (2020).

16. Langfelder, P. & Horvath, S. WGCNA: an R package for weighted correlation network analysis. BMC Bioinformatics 9, 559 (2008).

17. Morabito, S., Reese, F., Rahimzadeh, N., Miyoshi, E. & Swarup, V. hdWGCNA identifies co-expression networks in high-dimensional transcriptomics data. Cell Reports Methods 3, 100498 (2023).

18. Aibar, S. et al. SCENIC: single-cell regulatory network inference and clustering. Nature Methods 14, 1083–1086 (2017).

19. González-Blas, C. B. et al. SCENIC+: single-cell multiomic inference of enhancers and gene regulatory networks. Nature Methods 20, 1355–1367 (2023).

20. Huynh-Thu, V. A., Irrthum, A., Wehenkel, L. & Geurts, P. Inferring Regulatory Networks from Expression Data Using Tree-Based Methods. PLoS ONE 5, e12776 (2010).

21. Dann, E., Henderson, N. C., Teichmann, S. A., Morgan, M. D. & Marioni, J. C. Differential abundance testing on single-cell data using k-nearest neighbor graphs. Nature Biotechnology 40, 245–253 (2022).

22. Burkhardt, D. B. et al. Quantifying the effect of experimental perturbations at single-cell resolution. Nature Biotechnology 39, 619–629 (2021).

23. He, X., Cai, D. & Niyogi, P. Laplacian Score for Feature Selection in Advances in Neural Information Processing Systems (eds Weiss, Y., Schölkopf, B. & Platt, J.) 18 (MIT Press, 2005).

24. Hoekzema, R. S. et al. Multiscale Methods for Signal Selection in Single-Cell Data. Entropy 24, 1116 (2022).

25. Govek, K. W., Yamajala, V. S. & Camara, P. G. Clustering-independent analysis of genomic data using spectral simplicial theory. PLoS Computational Biology 15, e1007509 (2019).

26. DeTomaso, D. & Yosef, N. Hotspot identifies informative gene modules across modalities of single-cell genomics. Cell Systems 12, 446–456.e9 (2021).

27. Ghazanfar, S. et al. Investigating higher-order interactions in single-cell data with scHOT. Nature Methods 17, 799–806 (2020).

28. Kramer, B. A., Castillo, J. S. d. & Pelkmans, L. Multimodal perception links cellular state to decision making in single cells. Science 377, 642–648 (2022).

29. Weinreb, C., Rodriguez-Fraticelli, A., Camargo, F. D. & Klein, A. M. Lineage tracing on transcriptional landscapes links state to fate during differentiation. Science 367 (2020).

30. Street, K. et al. Slingshot: cell lineage and pseudotime inference for single-cell transcriptomics. BMC Genomics 19, 477 (2018).

31. Traag, V. A., Waltman, L. & Eck, N. J. v. From Louvain to Leiden: guaranteeing well-connected communities. Scientific Reports 9, 5233 (2019).

32. Ashburner, M. et al. Gene Ontology: tool for the unification of biology. Nature Genetics 25, 25–29 (2000).

33. Consortium, T. G. O. et al. The Gene Ontology knowledgebase in 2026. Nucleic Acids Research 54, D1779–D1792 (2025).

34. Ragueneau, E. et al. The Reactome Knowledgebase 2026. Nucleic Acids Research 54, D673–D681 (2025).

35. Liberzon, A. et al. The Molecular Signatures Database Hallmark Gene Set Collection. Cell Systems 1, 417–425 (2015).

36. Yu, G., Wang, L.-G., Han, Y. & He, Q.-Y. clusterProfiler: an R Package for Comparing Biological Themes Among Gene Clusters. OMICS: A Journal of Integrative Biology 16, 284–287 (2012).

37. Yu, G. & He, Q.-Y. ReactomePA: an R/Bioconductor package for reactome pathway analysis and visualization. Molecular BioSystems 12, 477–479 (2015).

38. Citri, A. & Yarden, Y. EGF–ERBB signalling: towards the systems level. Nature Reviews Molecular Cell Biology 7, 505–516 (2006).

39. Sorkin, A. & Zastrow, M. v. Endocytosis and signalling: intertwining molecular networks. Nature Reviews Molecular Cell Biology 10, 609–622 (2009).

40. Khoury, L. et al. Single-cell proteomics reveals cell-type-specific functional coordination in PBMCs. bioRxiv, 2026.09.11.751068 (2026).

41. Hicks, S. C., Townes, F. W., Teng, M. & Irizarry, R. A. Missing data and technical variability in single-cell RNA-sequencing experiments. Biostatistics 19, 562–578 (2018).

42. Xie, X. et al. Single-cell transcriptome profiling reveals neutrophil heterogeneity in homeostasis and infection. Nature Immunology 21, 1119–1133 (2020).

43. Muench, D. E. et al. Mouse models of neutropenia reveal progenitor-stage-specific defects. Nature 582, 109–114 (2020).

44. Licence, S., Persson, C., Mundt, C. & Mårtensson, I. The VpreB1 enhancer drives developmental stage-specific gene expression in vivo. European Journal of Immunology 33, 1117–1126 (2003).

45. Mårtensson, I. & Ceredig, R. Role of the surrogate light chain and the pre-B-cell receptor in mouse B-cell development. Immunology 101, 435–441 (2000).

46. An, X. et al. Global transcriptome analyses of human and murine terminal erythroid differentiation. Blood 123, 3466–3477 (2014).

47. Yip, B. H. et al. The U2AF1S34F mutation induces lineage-specific splicing alterations in myelodysplastic syndromes. Journal of Clinical Investigation 127, 2206–2221 (2017).

48. Olsson, A. et al. Single-cell analysis of mixed-lineage states leading to a binary cell fate choice. Nature 537, 698–702 (2016).

49. Kim, K. et al. Terminally Differentiating Eosinophils Express Neutrophil Primary Granule Proteins as well as Eosinophil-specific Granule Proteins in a Temporal Manner. Immune Network 17, 410–423 (2017).

50. Lawrence, S. M., Corriden, R. & Nizet, V. The Ontogeny of a Neutrophil: Mechanisms of Granulopoiesis and Homeostasis. Microbiology and Molecular Biology Reviews 82, 10.1128/mmbr.00057–17 (2018).

51. Overbeeke, C., Tak, T. & Koenderman, L. The journey of neutropoiesis: how complex landscapes in bone marrow guide continuous neutrophil lineage determination. Blood 139, 2285–2293 (2022).

52. Brightman, F. A. & Fell, D. A. Differential feedback regulation of the MAPK cascade underlies the quantitative differences in EGF and NGF signalling in PC12 cells. FEBS Letters 482, 169–174 (2000).

53. Hayashi, K. et al. Variable thresholds for phosphorylation targets of the ERK signaling pathway. Proceedings of the National Academy of Sciences 123, e2517889123 (2026).

54. Breda, J., Zavolan, M. & Nimwegen, E. v. Bayesian inference of gene expression states from single-cell RNA-seq data. Nature Biotechnology 39, 1008–1016 (2021).

